# Modelling reveals the potential of gene drives for dengue control

**DOI:** 10.64898/2026.12.05.771568

**Authors:** Yue Han, Jackson Champer

## Abstract

Dengue fever, primarily transmitted by *Aedes* mosquitoes, is a global health threat. No specific antiviral treatments are available, and the number of regions at risk is increasing. Genetic control strategies such as the Sterile Insect Technique have shown effectiveness in mosquito population management but require sustained and large-scale releases, necessitating investment of substantial labor and economic resources. Gene drives represent a promising alternative with possibly greater efficiency and lower resource requirements. However, their potential effects on *Aedes* population dynamics and dengue transmission remain poorly understood. Here, we developed an *Aedes*-specific individual-based model incorporating human populations and dengue transmission to evaluate different gene drive systems. Both suppression and modification homing drives substantially reduced dengue transmission under favorable parameters and provided considerable protection even with reduced performance and increased vulnerability to resistance. However, temporary protection was followed by a rebound in dengue infections after drive failure, potentially exceeding baseline transmission. These findings highlight the potential of gene drives for dengue control while emphasizing the need for detailed evaluation of their long-term epidemiological consequences.

## Introduction

Dengue fever, caused by dengue virus, is one of the most widespread and serious vector-borne diseases worldwide, with no specific treatment currently available (Zhang et al. 2025; Zeng et al. 2021; Malavige et al. 2023; Paz-Bailey et al. 2024). Although vaccines have been developed, antibody-dependent enhancement and imbalanced immunity across the four serotypes limit their application and efficacy (Yan et al. 2025). In recent years, dengue incidence has surged rapidly worldwide, with more than 14 million reported cases and over 10,000 deaths in 2024, the highest numbers ever recorded (Venkatesan 2024). Dengue is primarily transmitted by *Aedes* mosquitoes, including *Aedes aegypti* and *Aedes albopictus (Kristan et al. 2025)*. These mosquito species are also important vectors of other arboviral diseases, including chikungunya, Zika, and yellow fever (Lim et al. 2025). Because these *Aedes* mosquitoes thrive in tropical and subtropical climates, dengue remains particularly severe in these regions (Liu, Zhang, et al. 2023; Delrieu et al. 2023). Globally, dengue is estimated to cause approximately 100-400 million infections annually, although the majority are asymptomatic or result in mild illness and consequently remain undetected (WHO 2025). In 2024, Brazil alone reported around 6.5 million dengue clinical cases, accounting for nearly half of the global total (Queiroga et al. 2025; Ministério da Saúde 2024).

A variety of approaches have been deployed to control *Aedes* populations, including insecticide spraying, elimination of breeding sites, and environmental management. However, these methods are often limited by insecticide resistance (Al-Amin et al. 2023; Ma et al. 2021; Gan et al. 2021) and high operational costs (Durand et al. 2024), making long-term suppression difficult to achieve. Several genetic control strategies have also been developed. One example is the Sterile Insect Technique (SIT), in which large numbers of sterilized males are released to reduce population fertility (Bouyer 2024; Bourtzis and Vreysen 2021). Another strategy is *Wolbachia*-based control, in which mosquitoes infected with *Wolbachia* bacteria exhibit reduced competence for dengue virus transmission and can spread the *Wolbachia* infection through cytoplasmic incompatibility (Montenegro et al. 2024; Le Page et al. 2017). RIDL (Release of Insects carrying Dominant Lethals) releases transgenic males carrying a conditional dominant lethal gene, causing the death of offspring in a natural environment (Phuc et al. 2007). Although these methods have shown varying success in field applications (Gato et al. 2021; Lin et al. 2024; Pinto et al. 2021; Hoffmann et al. 2011; Zheng et al. 2019; Lim et al. 2024; Harris et al. 2011; Harris et al. 2012; Carvalho et al. 2015; Labbe et al. 2012; Spinner et al. 2022), they usually require repeated large-scale releases, resulting in substantial labor and financial costs.

Gene drives are genetic elements that bias their own inheritance and spread through populations in a super-Mendelian pattern (Bier 2022; Hay, Oberhofer, and Guo 2021). As a result, gene drives can either suppress mosquito populations by disrupting genes essential for survival or reproduction or modify populations by introducing beneficial cargo genes, such as antiviral effectors that block pathogen transmission (Chen et al. 2026; Zhang et al. 2026). Previous studies have demonstrated genetically modified mosquitoes with resistance to multiple dengue serotypes, including constructs that can protect against all four serotypes (Buchman et al. 2020; Speth et al. 2025; Ramyasoma et al. 2020; Franz et al. 2014).

Multiple gene drive systems have been developed in *Anopheles* malaria mosquitoes, including both population suppression (Xu et al. 2025; Morianou et al. 2026) and population modification drives (Carballar-Lejarazu et al. 2026; Yen et al. 2026). In *Aedes* mosquitoes, proof-of-principle gene drives have also been demonstrated (Li et al. 2020; Anderson et al. 2023; Anderson et al. 2024; Yang et al. 2025; Reid et al. 2022; Speth et al. 2025). However, further development and optimization are still needed to improve drive conversion efficiency and reduce fitness costs.

Experimental evaluation of gene drive efficiency has been limited to single-cross tests and cage studies. Consequently, modelling serves as a crucial bridge between these laboratory experiments and potential field applications (Frieß et al. 2023). Mathematical models have been used to describe the inheritance and spread of gene drive alleles, evaluate the effects of fitness costs and resistance, and identify the conditions required for successful population modification or suppression (Noble et al. 2018; Edgington and Alphey 2018; Xu and Bonsall 2025). Individual-based models provide a more detailed representation of population-level processes by simulating individual genetic inheritance, reproduction, dispersal, and survival, allowing the investigation of gene drive dynamics under spatially and temporally heterogeneous environmental conditions (Kim et al. 2023; Liu, Teo, et al. 2023).

Many models have been developed to predict the spread and performance of gene drives in large populations. However, most of them have not explored impacts on disease transmission. Although a few studies have investigated this question for malaria (Allegretti, Sun, and Champer 2025; Mondal, Sanchez, and Marshall 2024; Hancock et al. 2024), very few studies have developed models that simulate the interaction between genetic control strategies and dengue transmission. So far, the only example was MGDrivE2 (Wu et al. 2021), which incorporates the epidemiology of single-serotype dengue transmission. Several other studies have developed models incorporating SIT or *Wolbachia*-based control strategies (Mishra et al. 2018; Ferguson et al. 2015; Dorigatti et al. 2018; Tiley et al. 2026).

Despite these previous efforts, an individual-based, *Aedes*-specific model that incorporates seasonal mosquito dynamics and multi-serotype dengue transmission remains lacking for many types of gene drive. In this study, we developed such a model and evaluated representative population suppression and population modification homing gene drives, with a particular focus on dengue infection outcomes. We also investigated a challenging but practically relevant scenario in which a gene drive provides temporary protection against dengue but ultimately fails to persist. Specifically, we explored how release timing under seasonal mosquito dynamics influences gene drive performance and how transient protection affects dengue transmission after the drive is lost.

Our results showed that even gene drives with moderate conversion efficiency could substantially reduce dengue infections when functional resistance arose at a low rate, and that well-timed releases of imperfect drives could improve intervention outcomes. We further found that temporary protection could lead to varying degrees of dengue resurgence after the drive failed. Together, our work provides a better understanding of how gene drives influence mosquito population dynamics and dengue transmission, offering insights to guide release strategies and risk assessment for gene drive applications.

## Methods

### *Aedes* population dynamics

We developed an individual-based overlapping generation model in SLiM 4 (Haller and Messer 2023) with 1-week timesteps, which is applicable to *Aedes* mosquitoes in humid tropical regions where dengue outbreaks are most likely to occur. The larval stage lasts for one week (Maimusa et al. 2016; Rozilawati et al. 2017; Tejerina, Almeida, and Almiron 2009; Banerjee et al. 2022; Cui et al. 2021; Yang et al. 2020; Grech, Luduena-Almeida, and Almiron 2010), followed by density-dependent competition among larvae.

We applied two kinds of density growth curves in this model, the concave curve:

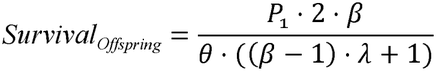

and the linear curve:

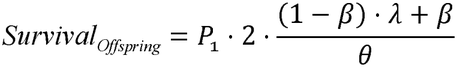

where the competition ratio (*λ*) is defined as the number of viable offspring divided by the expected number of offspring at normal equilibrium in the absence of transgenic individuals, *β* is the low-density growth rate (6 by default), *P*_1_ is the fraction of age 1 individuals and *θ* is the average number of offspring produced by a wild-type female per week (30 by default - while females are capable of producing more, many will not survive, even in ideal conditions).

The density growth curve in this model is concave when competition is more than expected (*λ* > 1) and a mixed curve of 50% concave and 50% linear curve if otherwise (Figure S1). It allows moderate but not dramatic compensation when the population is suppressed, as observed in real-life SIT programs (Bouyer 2023). Detailed explanation of density growth curves can be found in our previous work (Han and Champer 2025).

The pupal and young adult stages together last for another week (age 1), with all pupae surviving to adulthood (to reduce computational burden, the model only includes juveniles destined for survival at this density-independent stage) (Rozilawati et al. 2017; Sowilem, Kamal, and Khater 2013; Maimusa et al. 2016). This one-week period includes a preoviposition phase of approximately 2-4 days after female emergence (Maimusa et al. 2016; Delatte et al. 2009). The default survival probability of adult mosquitoes (age ≥ 2) decreases with increasing age (Harrington et al. 2008; Styer et al. 2007):

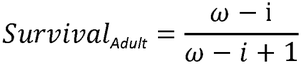

where *i* is the age of individual and *ω* is the maximum lifespan. In our model, maximum adulthood lasts 4 and 6 weeks for males and females, respectively. Thus *ω_m_* = 5 and *ω_f_* = 7. The average adult lifespan in our model for males and females was 1.42 weeks (Cui et al. 2021; Ritchie et al. 2011) and 2.67 weeks (Delatte et al. 2009; Goindin et al. 2015; Marinho et al. 2016), respectively. Females mate upon reaching adulthood (from age 2) and store sperm, with a low remating probability (0.05) during subsequent gonotrophic cycles (Velez, Alfonso-Parra, and Avila 2026; Degner and Harrington 2016), and any subsequent mating event is assumed to completely replace previously stored sperm. Each gonotrophic cycle lasts one week (Rebollar-Tellez et al. 1995; Trpis and Hausermann 1986). Females lay an average of 30 eggs per week if they take a blood meal during the gonotrophic cycle (actual Aedes will lay more eggs per batch, but as noted above, we only model eggs that do not experience density-independent mortality as juveniles). The default probability of obtaining a blood meal each week is set at 1.0, as *Aedes* mosquitoes in urban areas typically find blood meals relatively easily. This results in an estimated total of 80 eggs per female over a female’s lifetime, which corresponds to a semi-field experiment result (Cui et al. 2021).

*Aedes* mosquitoes display strong seasonality (Da Re et al. 2024; Petric et al. 2021; Goddard et al. 2021; Yang et al. 2021). Adult *Aedes aegypti* mosquito populations remain low during the dry season and increase from the start of the rainy season, with over 10-fold more mosquitoes captured per house at the peak in two studies (Che-Mendoza et al. 2021; Monaghan et al. 2016). In our model, the default capacity of adult *Aedes* is around 13,700 during the dry season, including ∼8,000 adult females. The middle 20 weeks per year (default seasonal duration - *d*) are designated as the rainy season, favorable for *Aedes* growth, during which capacity varies according to the seasonality formula:

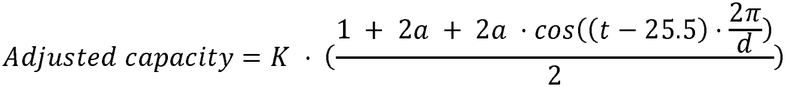

where *t* is the week since the start of the rainy season, *K* is the baseline capacity during the dry season, and *a* (default = 6.5) is the seasonal amplitude. This results in a peak adult population of approximately 117,000, including ∼66,000 adult females.

### Dengue transmission and immunology

The initial human population in our model is 10,000, and the default weekly population inflow and outflow rates were set to 0.00085 and 0.00075, respectively. These rates represent the combined effects of population entry (births and immigration) and population exit (deaths and emigration), corresponding to approximately 0.52% population growth per year. These values were selected to represent population turnover in a relatively mobile tropical urban setting and are within the range reported for recent demographic data from tropical and subtropical communities (World Bank 2026; Collaborators 2020).

In our simulation, the extrinsic incubation period of dengue in mosquitoes lasts one week, after which infected females can transmit the virus during subsequent blood meals. The intrinsic incubation period in humans also lasts one week, after which patients become infectious and recover after an additional week (Guzman et al. 2016). Traditional views suggest that following recovery, individuals gain lifelong immunity to the infecting dengue serotype (Khan et al. 2023; Imrie et al. 2007). However, rare cases of reinfection by the same serotype have been reported (Forshey, Stoddard, and Morrison 2016; Waggoner et al. 2016; de Alwis et al. 2011). Models considering the possibility of homotypic infection have also been developed (Anggriani et al. 2019). Therefore, we introduced a homotypic infection rate (default = 0.05) to simulate such incidences. Individuals also acquire short-term cross-immunity to other serotypes after primary infection. The duration of this period varies widely, from a few days to over a year, across different studies (Reich et al. 2013; Rothman 2011; Nishiura 2008). In our model, the default duration of cross-immunity is set to 16 weeks. A mosquito may in reality feed on patients infected with different dengue virus serotypes, thus carrying and transmitting multiple serotypes. However, cases of co-infection are rare. In our model, both vectors and hosts undergo mono-infection. Cases of vertical transmission of dengue in vectors have also been reported but occur at a very low rate (Golding et al. 2023; Granger Neto et al. 2022), so we do not consider it in this study.

A large proportion of the population at the beginning of our simulations (default = 0.8) has pre-existing immunity to one serotype (Salje et al. 2019; Carabali et al. 2017; Chiaravalloti-Neto et al. 2019; Masyeni et al. 2023; Li et al. 2021), but has already passed the cross-immunity phase. The immune serotype of each individual is randomly assigned. Hyperendemicity, where multiple serotypes co-circulate, is possible (Villabona-Arenas et al. 2014; Shrivastava et al. 2018). However, single-year dengue outbreaks often feature the dominance of one or two serotypes (Hsieh 2018).

During long dry seasons, the probability of dengue persistence in any specific area is very low, and the factors that account for this are unclear. In most regions, dengue outbreaks start yearly in the wet season. We thus repeatedly introduce dengue into our population to represent either dengue arriving from an outside source or an initial outbreak from low-level persistence in our population (that is not explicitly modeled). The probability of introducing a dengue virus carrier into the population was assumed to vary periodically over a seasonal cycle. Previous studies have shown seasonal variation in dengue importation risk (Lai et al. 2018; Gossner et al. 2022). For example, in Brazil, dengue activity typically peaks during the austral summer and autumn (approximately December to May), while travel-associated dengue cases from South America have been reported to peak around March (Schwartz et al. 2008). These findings support the general pattern of a seasonally varying introduction risk that rises towards the middle of the transmission season and subsequently declines. Accordingly, we represented the weekly probability of introducing a human dengue virus carrier using a simplified function:

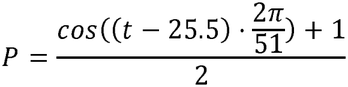

where (t) denotes time within the modelled seasonal cycle. The function captures a generic periodic pattern, with a maximum near the middle of the cycle and lower probabilities towards its beginning and end. On average, 25 human dengue carriers are introduced per year. At the beginning of each cycle, a dominant serotype is randomly selected with a proportion between 0.5 and 1.0, while the remaining serotypes share the remaining proportion randomly. This proportion determines the serotype of the virus carried by the introduced dengue carrier. This approach allows both the co-circulation of multiple serotypes and the dominance of a single serotype to occur in our model.

The default host-to-vector (*R_H-V_*) and vector-to-host (*R_V-H_*) transmission rates are 0.4375 and 0.6, respectively. It is worth noting that mosquitoes may take more than one bite to get enough blood before reproduction (Scott and Takken 2012). To simplify the model, we consider 1 bite per gonotrophic cycle and assign a relatively higher transmission rate than some previous studies (Aguiar et al. 2022; Lee et al. 2021; Luo, Teng, and Zhao 2023; Derouich, Boutayeb, and Twizell 2003).

### Gene drive strategies and releases

CRISPR-based homing drives are a well-studied class of gene drives that can bias inheritance by converting wild-type alleles into drive alleles in the germline. In a typical homing drive, Cas9 and guide RNA (gRNA) are expressed in the germline, where Cas9 cleaves the homologous wild-type chromosome in drive heterozygotes. The resulting DNA break can be repaired by homology-directed repair using the drive chromosome as a template, thereby copying the drive construct onto the previously wild-type chromosome and producing super-Mendelian inheritance. However, end-joining repair can instead generate resistance alleles that are no longer recognized by the drive. Functional resistance alleles (R1) retain sufficient target gene function and can therefore persist and outcompete the drive, whereas nonfunctional resistance alleles (R2) disrupt target gene function and may be removed by selection when the target gene is essential. Note that nonfunctional resistance can still negatively affect the drive, especially if it is configured for population suppression.

In this study, we considered two well-known types of homing drives: a female fertility suppression drive and a modification rescue drive that targets an essential gene. The female fertility suppression drive targets a haplosufficient female fertility gene. Because the target is required specifically for female fertility, females that lack a wild-type allele or functional resistance allele are sterile, whereas males remain fertile. The modification drive targets a gene required for viability in both sexes and carries a recoded copy of the target gene as a rescue element. The recoded copy provides a functional target gene while being resistant to cleavage by the drive. Consequently, nonfunctional alleles can be selectively eliminated because they cannot provide the required gene function in the absence of the rescue element of the drive. They are removed in nonfunctional resistance allele homozygotes, which are nonviable. Another modification drive considered in a subset of simulations targets a haplolethal gene, for which any genotype containing even one nonfunctional resistance allele is nonviable (two functional gene copies are required - even drive/nonfunctional resistance heterozygotes are nonviable).

In our work, the default drive conversion rate, which represents the conversion of wild-type alleles into drive alleles in the germline of drive heterozygotes, is set to 0.8. To date, this is the highest conversion rate achieved on average in *Aedes* mosquitoes and a relatively promising value for achieving efficient drive performance (Anderson et al. 2023). Among wild-type alleles in the germline of drive heterozygotes that are not converted into drive alleles, 50% become resistance alleles. These resistance alleles can either be functional or nonfunctional, with the exact ratio depending on the functional resistance occurrence rate variable parameter. Resistance alleles can also form during the embryonic stage through maternal deposition if the mother carries Cas9 and gRNA, with a default embryo resistance rate of 0.1. Any wild-type alleles in offspring can be converted, regardless of which parent they are inherited from. These default parameters were selected to represent an efficient but imperfect drive system that may be practically achievable in the near future.

In simulations evaluating drive performance, newly eclosed male drive heterozygotes were released at the beginning of the first year at a release size corresponding to 0.0025 of the off-season adult population, except when the effects of release timing were explored. Simulations span 20 years unless otherwise indicated.

### Fitness costs

Fitness cost refers to the disadvantage of a drive carrier in survival, reproduction, and other aspects of fitness compared with a wild-type individual. Fitness costs may arise for various reasons. For drives targeting an essential gene, somatic expression of Cas9 and gRNA could lead to gene disruption in somatic cells of drive heterozygotes. For the modification rescue drive, fitness costs could arise from the cargo, incomplete rescue from the recoded copy of the target gene, or potentially from other drive components.

Fitness costs associated with different drive systems may affect different aspects of fitness. In our model of a suppression drive targeting a haplosufficient female fertility gene, we imposed a 30% fitness cost on female drive heterozygotes by default (Xu, Fang, et al. 2026), which reduced their offspring number by the same proportion.

For the modification rescue drive, part of the fitness cost was reflected in reduced larval survival. This effect was divided into two components: offspring viability and larval competitiveness. Importantly, when fitness costs reduced the number of surviving offspring, the subsequent larval competition stage may exhibit compensation, as discussed above, thereby offsetting the initial reduction in offspring survival. We balanced the contributions of fitness costs to offspring viability and larval competitiveness so that the fitness cost itself would not substantially influence total population dynamics, allowing us to potentially more accurately evaluate the effects of the drive. Fitness costs also reduced adult survival rate each week by the same proportion. By default, we assigned a 10% fitness cost to drive homozygotes, corresponding to a fitness value of 90%. The fitness value of drive heterozygotes was calculated multiplicatively as the square root of that of drive homozygotes. Note that because fitness costs affect both larval and adult survival, the overall disadvantage of drive carriers relative to wild-type individuals is greater than this nominal fitness value alone would suggest. The default values of all parameters are provided in Table S1.

### Data collection and analysis

We used the High-Performance Computing Platform of the Center of Life Science at Peking University to carry out simulations. Results were analyzed and visualized using Python. All models, data, and scripts can be found on GitHub (https://github.com/Hanyue22/Aedes-model-with-dengue-transmission).

## Results

### Model Baseline

We built an *Aedes*-specific model incorporating dengue transmission and host immunity (Figure 1A). We first evaluated the baseline performance of the model without gene drive release. The results showed that dengue infections reached a dynamic equilibrium, with the annual peak in weekly new infections generally ranging between 30 and 40 cases (Figure 1B). The peak in dengue infections occurred slightly after the peak in the *Aedes* population, suggesting a temporal lag between vector abundance and dengue transmission. Although the average weekly infection dynamics showed a relatively consistent annual pattern, individual simulations exhibited substantial variation in the timing and magnitude of infections across years and replicates (Figure S2A), producing more variable epidemic dynamics that are closer to those observed in real-world dengue transmission (Oidtman et al. 2019).

**Figure 1.**
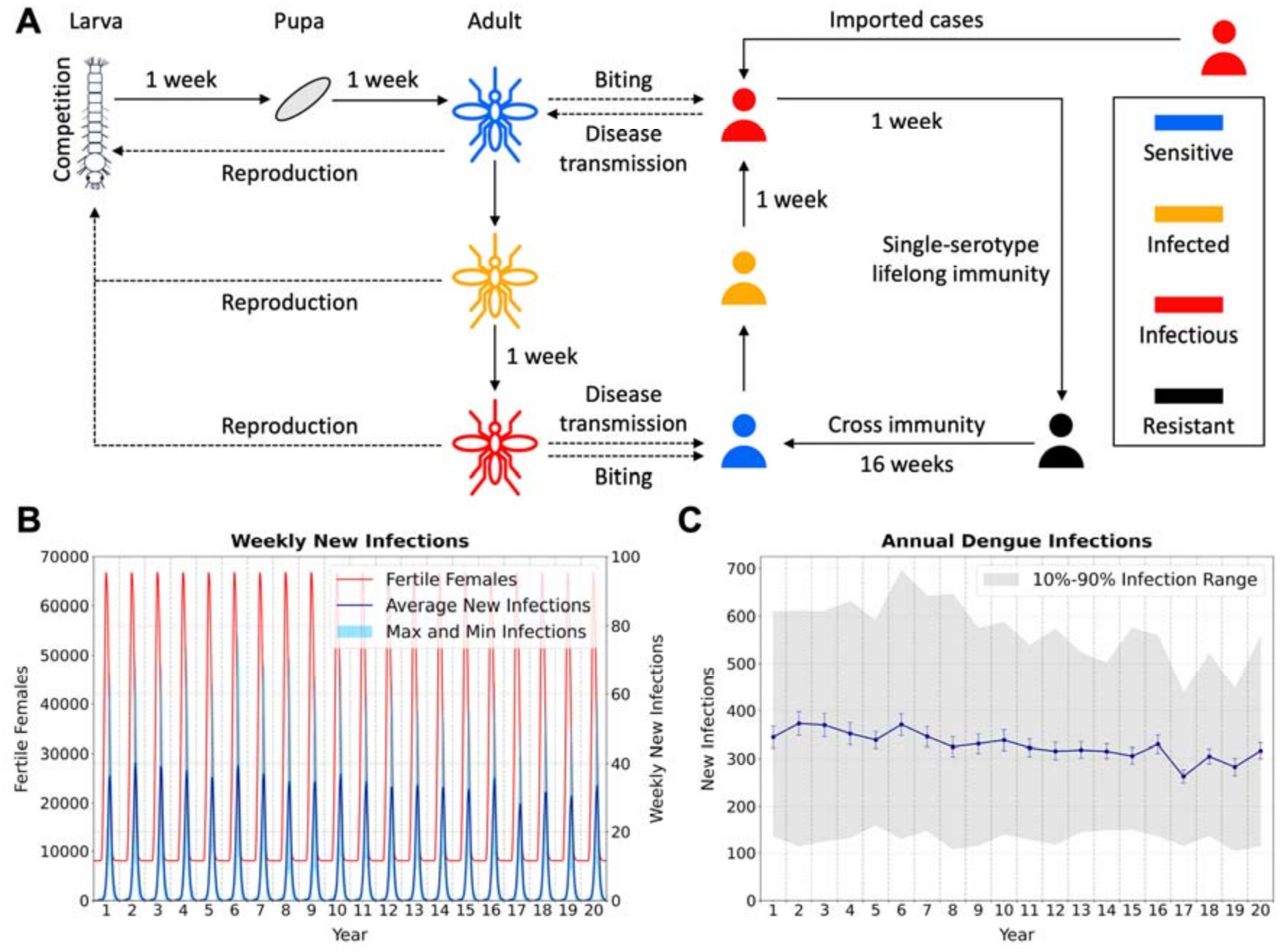
The model and its baseline output. **(A)** Dengue transmission flow diagram. *Aedes* mosquitoes progress through larval, pupal, and adult stages. Adult mosquitoes acquire dengue virus through blood feeding and become infectious after a one-week extrinsic incubation period. In humans, infection progresses from the infected to infectious state after a one-week intrinsic incubation period, followed by recovery one week later. Recovered individuals acquire lifelong immunity to the infecting serotype and 16-week temporary cross-immunity to other serotypes. Imported dengue cases are introduced seasonally. **(B)** Mean weekly adult *Aedes* population and dengue infections across 100 replicates. The light blue shaded area represents the minimum–maximum range of weekly dengue infections. **(C)** Mean annual dengue infections across 100 replicates, with error bars representing the standard error of the mean. Imported cases are excluded from all results.

The mean annual number of dengue infections was 328 cases per year, with annual totals typically ranging from approximately 100 to 700 cases across simulations (Figure 1C). This level of incidence is consistent with dengue burden in tropical and subtropical regions where dengue is highly prevalent. For example, in Paraná State, Brazil, municipalities with populations of approximately 10,000 people recorded average annual confirmed dengue incidence, normalized to 10,000 population, ranging from 282 cases in Tupãssi to 463 cases in Santa Tereza do Oeste during 2015-2024 (Secretaria de Estado da Saúde do 2026).

We also explored the relationship between *Aedes* population size and dengue infection intensity (Figure S2B). Notably, reducing the off-season female population from 8,000 to 6,000 resulted in over a 50% reduction in total dengue infections, whereas increasing the population above the default level led to progressively larger increases in infections. This nonlinear relationship suggests that *Aedes* population suppression may have a greater-than-linear effect on reducing dengue transmission.

### Performance of female fertility suppression drive in population suppression and dengue control

We then evaluated the performance of a suppression homing drive targeting a female fertility gene (Figure 2A). We first examined drive performance assuming no emergence of functional resistance. The results showed that, with a drive conversion rate of 0.75 and a 5% fitness cost for female heterozygotes, the drive could substantially suppress the population, and increasing the conversion rate to 0.8 enabled population elimination within approximately 3 years under moderate fitness costs (Figure 2B). Even when both drive conversion rate and female somatic fitness were low (0.7 and 0.5, respectively), the drive maintained sustained population suppression, with the fertile female population stabilizing at approximately 50% of its baseline level. Consistent with our baseline evaluation, this level of population suppression substantially reduced dengue transmission, with total new infections (excluding imported cases) over the 20-year simulation period decreasing by more than 75% (Figure 2C).

**Figure 2.**
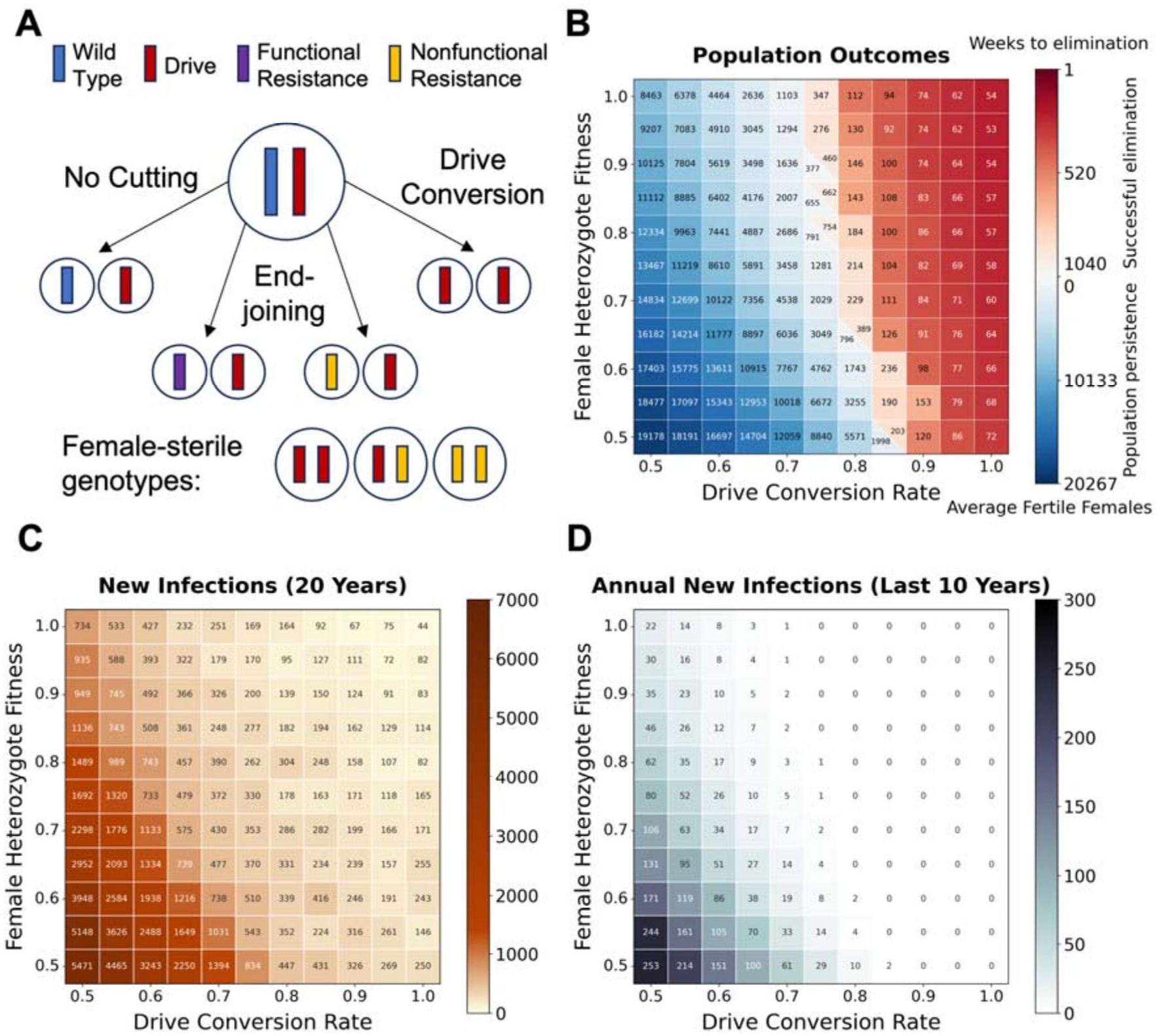
Performance of female fertility homing suppression drive for population suppression and dengue reduction. **(A)** The diagram shows the inheritance outcomes of drive heterozygotes following homing, resistance allele formation, or no cutting, as well as the genotypes associated with female sterility. **(B)** Population outcomes following the release of drive heterozygous males into a wild-type population. With default performance parameters and varying drive conversion and female somatic fitness, we recorded the time to population elimination (1040 weeks at maximum) or the average number of fertile females of the last 10 years. The maximum value of the blue population color bar corresponds to the baseline population without drive release. Squares with two colors indicate that both elimination success and failure happened in different simulations. **(C)** Average total dengue infections during the 20 years of each simulation. **(D)** Average annual dengue infections in the last 10 years. Imported dengue cases are excluded. Each point had 10 replicates.

We further examined dengue infections during the final 10 years of the simulations, when the mosquito population had reached a new equilibrium. Notably, dengue transmission was strongly reduced across most parameter combinations even under relatively low drive performance (Figure 2D). These results suggest that sustained population suppression by a homing drive could provide substantial long-term reductions in dengue transmission, with the potential for even greater benefits over longer periods of deployment.

### Impact of functional resistance alleles on efficiency of the suppression drive

Although efforts have been made to minimize functional resistance alleles that can outcompete a drive, emergence of such alleles remains possible during large-scale real-world gene drive releases. We therefore explored its impact on drive performance and dengue control. As expected, functional resistance emergence substantially weakened long-term population suppression. When the relative fraction of resistance alleles that were functional (the functional resistance rate) exceeded 5 × 10⁻⁵, populations in simulations that did not achieve rapid elimination generally recovered to the baseline level during the latter part of the simulation period (Figure 3A), suggesting that reducing functional resistance may be important for achieving population elimination. Of note, simulations with higher drive conversion efficiency would have a decent chance of avoiding functional resistance and eliminating the population with a functional resistance rate of 10^-4^. This is because rapid population elimination reduced the time that functional resistance could form. This indicates that suppression drives aiming to reduce but not eliminate a population have substantially higher performance requirements in terms of reducing functional resistance.

**Figure 3.**
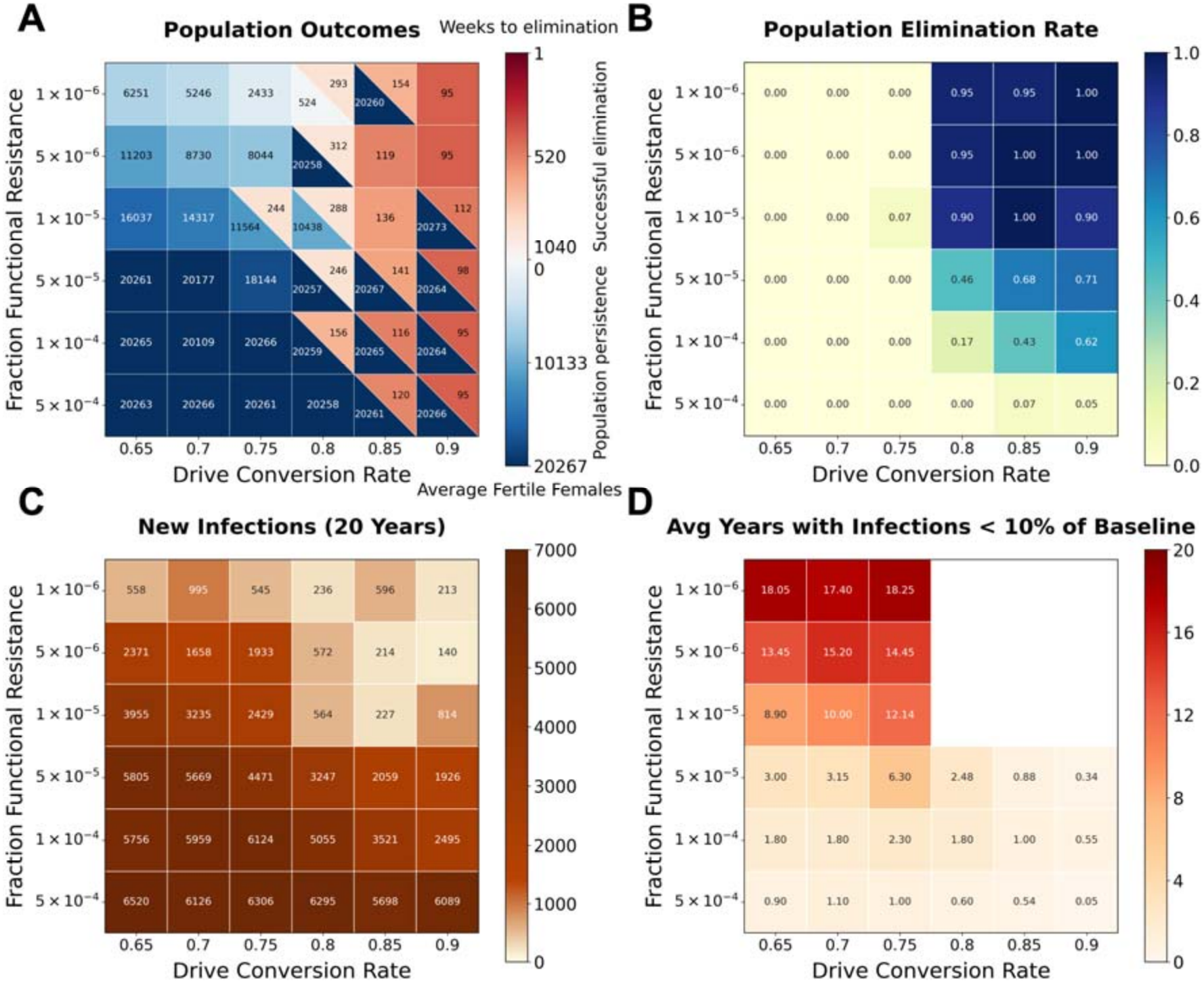
Effects of functional resistance on suppression drive performance and dengue control. The fraction functional resistance is the fraction of total resistance alleles that are functional. The total germline resistance rate was fixed at 0.1, constraining the maximum drive conversion rate to 0.9. **(A)** Population outcomes following the release of drive heterozygous males into a wild-type population. Time to population elimination (1040 weeks at maximum) or the average number of fertile females of the last 10 years is shown. The maximum value of the fertile-female population color bar corresponds to the baseline population without drive release. Squares with two colors indicate that both elimination success and failure happened in different simulations. **(B)** Proportion of simulations resulting in successful population elimination for each parameter combination. **(C)** Average total dengue infections during the 20-year simulations. **(D)** Average number of years when annual dengue infections remained below 10% of the baseline level. Imported dengue cases are excluded. Each point had at least 20 replicates.

The impact on dengue control was similarly pronounced. When the fraction of functional resistance alleles reached 5 × 10⁻⁴, the drive had little effect on total dengue infections over the 20-year simulation period due to rapid population recovery (Figure 3C). However, even when the drive ultimately failed to eliminate the population, it may provide substantial dengue protection before losing its suppressive effect. To evaluate this temporary protection, we focused on simulations in which the population persisted (Figure 3D). Parameter combinations with drive conversion rates above 0.8 and functional resistance rates below 10⁻⁵ were excluded because they almost always resulted in successful elimination (>90% of simulations). For the remaining parameter combinations, we increased the number of replicates to obtain at least 20 simulations with population persistence. In these simulations, protection duration (defined as over 90% reduction in dengue infections) generally increased with drive conversion rate from 0.65 to 0.75, whereas higher conversion rates (>0.8) were associated with shorter periods of protection. This pattern likely reflects the faster spread of highly efficient drives. They could often eliminate the population, but when elimination nevertheless failed, functional resistance alleles had an increased fitness advantage and could thus propagate more rapidly through the population. This quickly increased dengue infections to pre-drive levels. Notably, even with a moderate drive conversion rate of 0.75 and a relatively high functional resistance rate of 5 × 10⁻⁵, the drive maintained dengue infections below 10% of the baseline level for an average of 6.3 years. Thus, even when functional resistance emergence compromises long-term population suppression, a suppression drive may still provide significant shorter-term dengue control.

### Rebound of dengue infections following suppression drive failure

The serotype-specific lifelong immunity generated by dengue infection raised the possibility that temporary suppression could alter population susceptibility and lead to a more pronounced infection rebound after drive failure. To examine this effect, we fixed the drive conversion rate and female heterozygote fitness at 0.7 and disabled spontaneous functional resistance emergence. Instead, we introduced ten functional resistance alleles randomly at the beginning of years 2, 4, 6, 8, 10, or 12 to induce drive failure at different timepoints. Such outcomes would be nearly identical to natural functional resistance emergence at a moderate rate but allow us to control the timing for analysis of outcomes.

The drive rapidly spread through the population during the first year and stably suppressed the *Aedes* population without causing elimination (Figure S3). Dengue transmission during this period of population suppression was substantially reduced but not completely eliminated (Figure 4A). Following introduction of functional resistance alleles, they rapidly increased in frequency, and the mosquito population recovered to approximately its baseline level within one year. When drive failure occurred in year 2, subsequent dengue infections showed little difference from the baseline trajectory. In contrast, failure at later time points was followed by progressively higher annual dengue infections, with the difference from baseline becoming more significant as the duration of prior suppression elongated. The 10%-90% infection ranges also shifted upward following later drive failure, indicating not only a higher mean burden but also a greater potential for high-incidence years.

**Figure 4.**
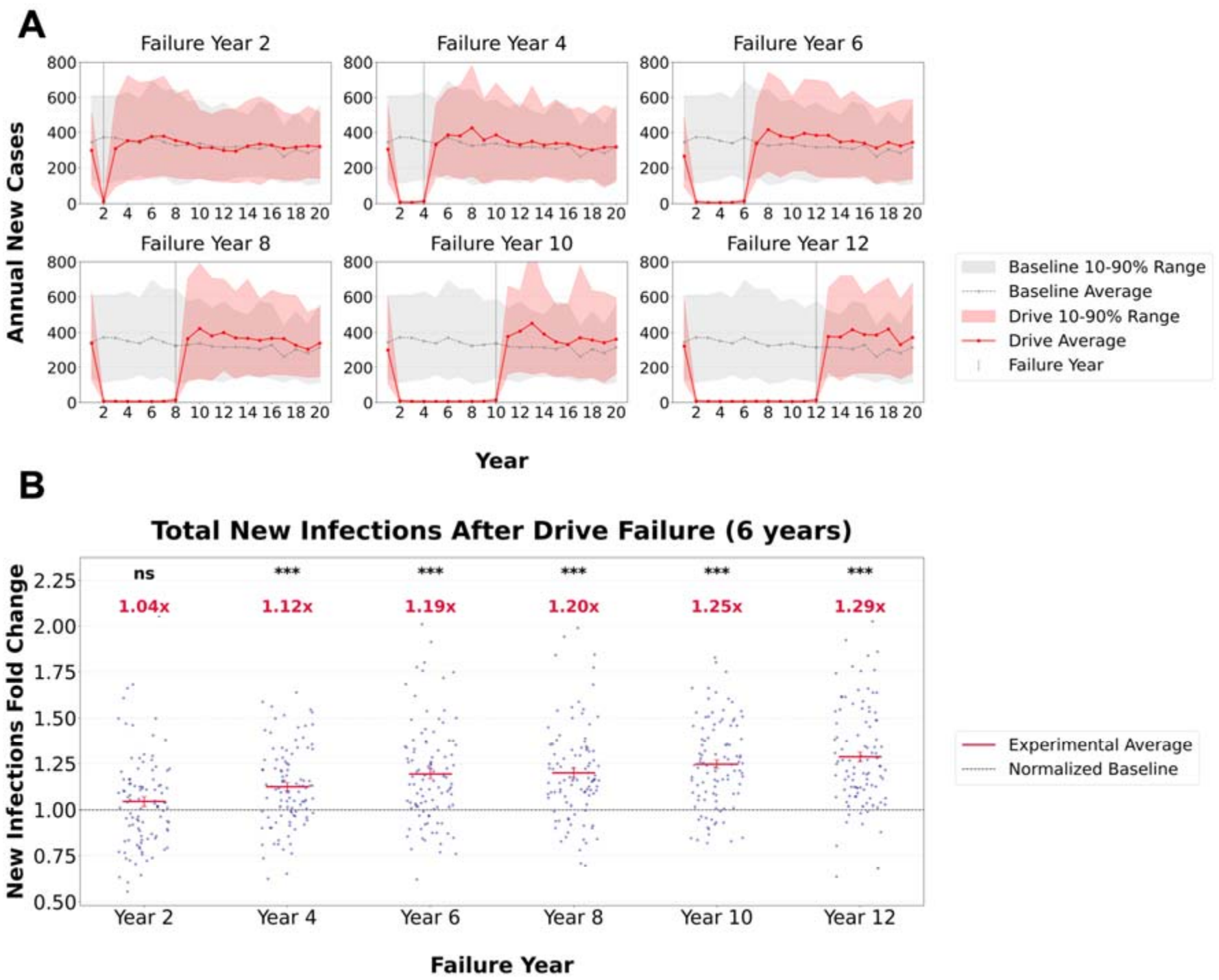
Rebound of dengue infections following suppression drive failure. **(A)** Annual dengue infections following the artificial introduction of functional resistance alleles at different time points. The drive conversion rate and female heterozygote fitness were both fixed at 0.7. Functional resistance alleles were introduced at the specified failure years. The dotted vertical line indicates the year of drive failure. **(B)** Fold change in total dengue infections during the 6-year period from 2 to 7 years after drive failure, relative to the corresponding period in the baseline simulation. Each failure year was simulated with 100 replicates. Imported dengue cases are excluded. Statistically significant differences compared to the no-drive control simulations were assessed using t-tests: ns, *p* ≥ 0.05; *, *p* < 0.05; **, *p* < 0.01; ***, *p* < 0.001.

To quantify the effect of temporary population suppression on subsequent dengue transmission, we compared dengue infections during a 6-year window beginning 2 years after drive failure with the corresponding period in the baseline simulations. The relative infection burden increased steadily with the duration of prior suppression, from 1.04-fold following failure in year 2 to 1.29-fold following failure in year 12 (Figure 4B). These results indicate that prolonged population suppression can be followed by a dengue rebound that exceeds baseline transmission, with the magnitude of the rebound increasing with the duration of suppression. Despite this rebound, total dengue cases were still substantially reduced over the course of the whole simulation.

### Optimizing release strategy to enhance drive performance

The optimal approach to improve suppression drive performance would be to increase drive conversion rate, reduce fitness costs, and minimize the generation of functional resistance alleles. However, these parameters may be constrained by the availability of suitable promoters for both Cas9 and gRNAs, as well as limitations associated with gRNA target sites. We therefore explored whether optimizing the release strategy could improve the performance of a suppression drive.

Because *Aedes* population size and dengue transmission vary seasonally, and drive spread interacts with these population dynamics, we hypothesized that release timing could affect suppression outcomes. We released the female fertility suppression drive at different time points during the year, using default drive parameters and a relative functional resistance rate of 0.001 or 0.01. We then evaluated the average fertile female population during the period from one to two years after release (Figure 5A). Suppression outcomes varied substantially with release timing. Both scenarios showed a clear U-shaped pattern, with the strongest suppression occurring if releases took place between weeks 13 and 19 for functional resistance rates of 0.001 and 0.01, respectively, and the weakest suppression with a release at week 40. The fertile female population under the best-performing release times was approximately half that under the least effective release times.

**Figure 5.**
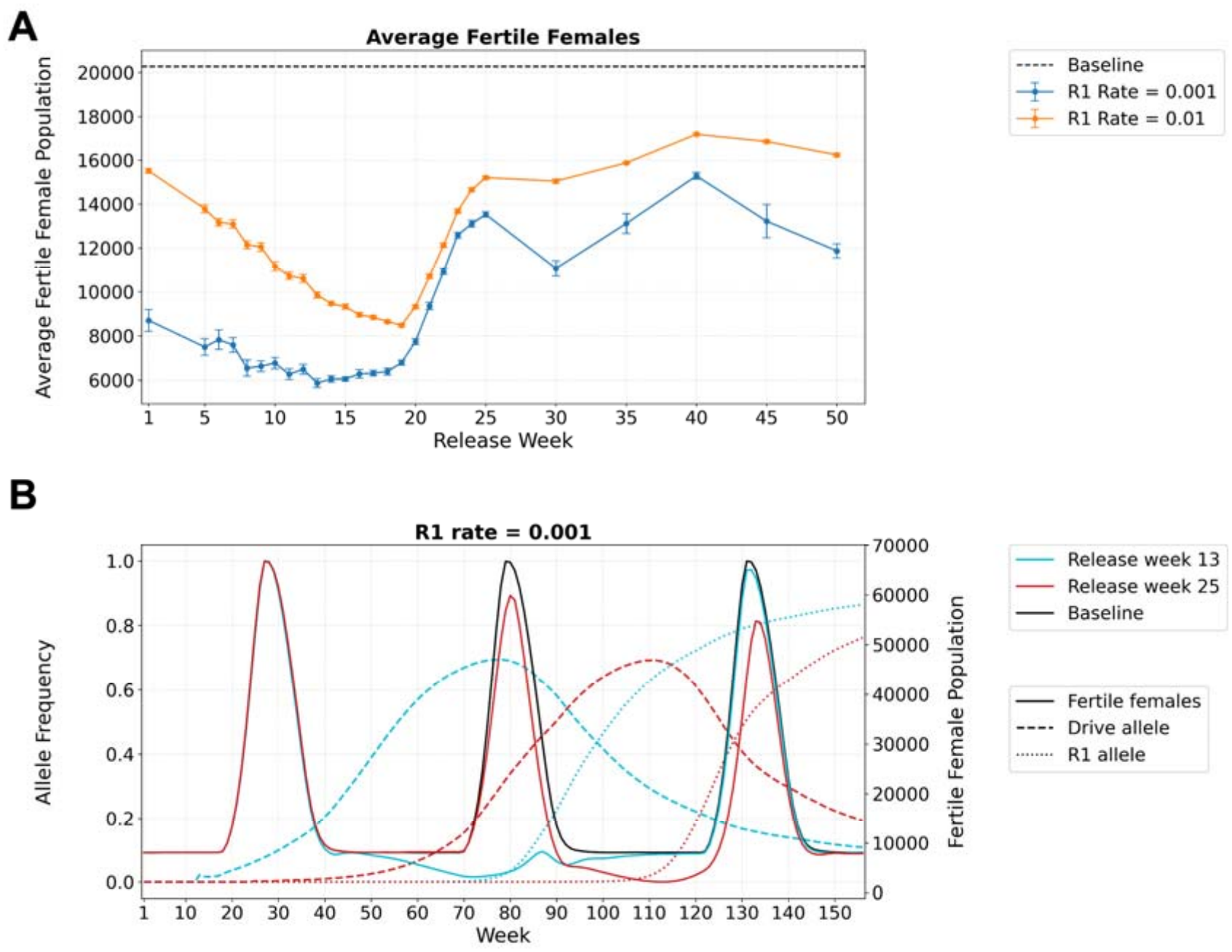
Effect of release timing on suppression drive performance in the presence of functional resistance. Drive conversion rate and female somatic fitness were fixed at default values, while relative functional resistance rates were set to 0.001 or 0.01. **(A)** Average number of fertile females during the period from one to two years after drive release. Each point represents 10 replicates. **(B)** Dynamics of fertile female population and allele frequencies following drive release at week 13 or week 25 under a functional resistance rate of 0.001. R1 - functional resistance.

We next examined how release timing affected the interaction between drive dynamics and seasonal population fluctuations (Figure 5B). With release in week 13, the drive with a functional resistance rate of 0.001 reached its highest frequency around the middle of the second year, coinciding with the seasonal increase in the *Aedes* population. This allowed the drive to significantly suppress the seasonal population peak, reducing the fertile female population to below 10,000 before functional resistance allele frequency increased and the population began to recover. In contrast, when the drive was released in week 25, its frequency peaked during the subsequent off-season. Functional resistance alleles therefore emerged and spread before the seasonal increase in the *Aedes* population, leaving the drive with little suppressive effect by the time the mosquito population reached its peak. The seasonal peak is also when most dengue transmission takes place. These results demonstrate that release timing can substantially affect suppression drive performance by determining the relative timing of drive spread and functional resistance emergence. Optimizing release timing may therefore improve the performance of suppression drives and enhance their potential for dengue control.

We also explored a sequential release strategy in which a second drive is introduced to target functional resistance alleles. This may be possible if the functional resistance sequence is highly constrained. The original suppression drive was released at week 1 using the default drive conversion rate and female fitness, followed by release of a second drive targeting functional resistance alleles, termed DR_V2, at week 40. DR_V2 was a slightly improved system. It had a drive conversion rate of 0.9 and a female somatic fitness of 0.7, and it was assumed not to generate functional resistance alleles. DR_V2 reduced the frequency of functional resistance alleles in the population but did not fully eliminate them or achieve population elimination (Figure S4A). This was because the remaining wild-type alleles became effectively resistant to DR_V2. They could not be cleaved by DR_V2 and did not incur a fitness cost. As a result, neither drive could be maintained at high frequency, leading to repeated cycles of allele frequency changes and corresponding fluctuations in the fertile female population (Figure S4A-B). In some years, the mosquito population was significantly reduced. This suggests that a second drive targeting functional resistance alleles may provide an additional strategy for overcoming resistance, but its effectiveness would be intermediate at best without also being able to target wild-type alleles. Additionally, resistance alleles with different sequences may be generated in the drive systems, thus requiring multiple gRNAs in DR_V2, further complicating its molecular construction.

### Performance of modification drives for dengue control

While suppression drives can directly reduce mosquito populations and dengue transmission, their long-term performance can be strongly affected by the emergence of functional resistance and by fitness costs associated with the drive. Modification drives provide an alternative strategy by reducing mosquito capacity for dengue transmission rather than relying on sustained population suppression. These drives suffer less than suppression drives from functional resistance, but they are more likely to generate such alleles (or similar alleles) in the first place. This is because they have a recoded sequence, which could be used to form resistance alleles, and their cargo genes may suffer mutational inactivation (which likely happens often due to the high error rate of homology-directed repair compared to normal DNA replication), creating a form of resistance to the drive system.

We therefore evaluated a modification drive carrying a cargo gene preventing transmission of all four dengue virus serotypes. It targeted an essential viability gene (Figure 6A). The drive contains a recoded copy of the target gene that provides functional complementation while remaining resistant to cleavage by the drive. The target gene can be either haplosufficient or haplolethal. For a haplosufficient target, one functional copy is sufficient for viability, so only offspring carrying two nonfunctional resistance alleles are nonviable. In contrast, a haplolethal target requires two functional copies for viability, meaning that any offspring carrying a nonfunctional resistance allele is nonviable.

**Figure 6.**
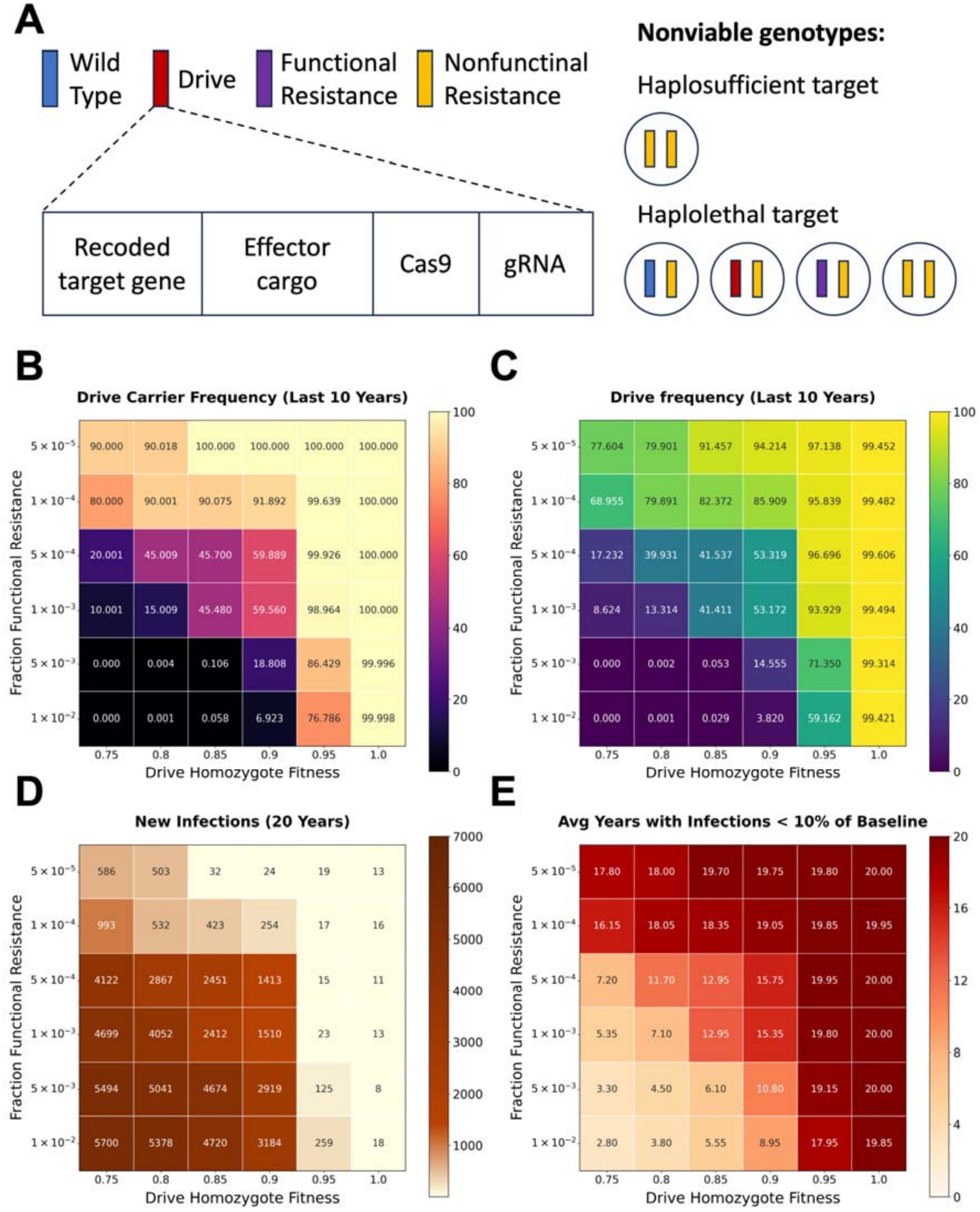
Performance of a modification drive for dengue control. **(A)** Mechanism of the modification drive targeting an essential viability gene. The drive carries a recoded copy of the target gene together with a cargo, Cas9, and gRNAs. The recoded target gene restores gene function while remaining resistant to cleavage by the drive. Genotype viability differs depending on whether the target gene is haplosufficient or haplolethal. **(B)** Average drive carrier (heterozygotes and homozygotes) frequency during the last 10 years of each simulation. **(C)** Average drive frequency during the last 10 years of simulation. **(D)** Total dengue infections over the 20-year simulation period. **(E)** Average number of years during which annual dengue infections remained below 10% of the baseline level. 20 replicates were simulated for each parameter combination. Imported dengue cases are excluded.

We first evaluated the modification drive targeting a haplosufficient gene. Since the efficiency of a modification drive is mostly influenced by its fitness cost and functional resistance emergence (it will spread to 100% reasonably quickly unless drive conversion efficiency is very poor compared to fitness costs), we varied drive homozygote fitness and the functional resistance rate while keeping other parameters at their default values. In all these simulations, the drive reached high frequency, but unless functional resistance rates were low, they would form and slowly outcompete the drive (compared to suppression drives, which are rapidly outcompeted), with the speed depending on the fitness cost (Figure S5). Both drive carrier frequency and drive frequency increased substantially when drive homozygote fitness exceeded 0.9 and the functional resistance rate was below 10⁻⁴ (Figure 6B-C). Although functional resistance emergence would ultimately reduce the frequency of the drive, a high-fitness drive under low functional resistance occurrence could persist in the population for an extended period, maintaining substantial cargo coverage.

We next evaluated the corresponding effect on dengue transmission. Consistent with the drive frequency results, total dengue infections over the 20-year simulation period were substantially reduced when drive homozygote fitness exceeded 0.9 and the functional resistance rate remained below 10⁻⁴ (Figure 6D). Even under less favorable drive performance, the modification drive could still provide several years of substantial protection, with annual dengue infections remaining below 10% of the baseline level (Figure 6E). These results suggest that a modification drive can provide prolonged dengue protection even when functional resistance alleles eventually limit its persistence.

While cargo genes can be tested in the laboratory for high efficiency, their effectiveness in the field may be more variable due to genomic diversity in both mosquito and virus populations. We thus examined the impact of cargo efficacy on dengue control. We fixed the drive parameters at their default values with a functional resistance rate of 10⁻³ and varied drive homozygote cargo immunity and immunity loss in heterozygotes (compared to drive homozygous condition). Homozygous cargo immunity had a stronger effect on dengue control, with higher immunity substantially reducing total infections and extending the duration of effective protection (Figure S6A-B). Decreasing the loss of immunity in heterozygotes also enhanced protection, but its effect was less pronounced.

We next compared modification drives targeting haplosufficient and haplolethal genes under the same drive and cargo parameters. For both architectures, the drive conversion rate was fixed at 0.6, all remaining wild-type alleles were converted to nonfunctional resistance alleles in the germline, and drive homozygote fitness was set to 0.7. Functional resistance emergence was not considered, and homozygous and heterozygous cargo-mediated immunity were set to 0.8 and 0.3, respectively. Under these conditions, the drive targeting the haplolethal gene rapidly spread and fixed in the population, whereas the drive targeting the haplosufficient gene stabilized at a lower frequency with nonfunctional resistance alleles persisting in the population (Figure S7A). This difference resulted in lower dengue burden for the haplolethal-targeting drive (Figure S7B), especially with a relatively large difference between the immunity of drive homozygotes and heterozygotes. These results suggest that targeting a haplolethal gene can improve modification drive performance and dengue control by imposing stronger selection against nonfunctional resistance alleles, though this would only be the case when moderate to high fitness costs prevent fixation when using a haplosufficient target. Further, developing such a drive may be more challenging because insufficient functional complementation by the recoded target gene could impose a greater fitness cost and compromise drive performance (Chen, Xu, and Champer 2023).

### Rebound of dengue infections following modification drive failure

In contrast to suppression drives, functional resistance allele frequency increased more slowly in the modification drive systems. This slower increase results in a more gradual loss of the drive, rather than a rapid collapse. We therefore asked whether this smoother loss of the drive could reduce dengue rebound after drive failure.

We fixed the functional resistance rate at 0.005 and varied drive homozygote fitness from 0.75 to 0.90 to alter the duration of drive-mediated protection (a fitness of 0.95 and above would provide protection beyond the timeframe of our model). We then recorded the change of drive carrier frequency in females, wherein which the cargo takes effect. Female drive carrier frequency increased rapidly and reached its peak by the end of the first year when functional resistance also began to emerge (Figure 7A and Figure S8A). Increasing drive homozygote fitness delayed both the increase of functional resistance allele frequency and the loss of drive. At the lowest fitness value (0.75), female drive carrier frequency began to decline around year 3, and drive was nearly lost from the population by the end of year 6. In contrast, at the highest fitness value (0.90), the decline began around year 6, and drive carriers persisted until year 16.

**Figure 7.**
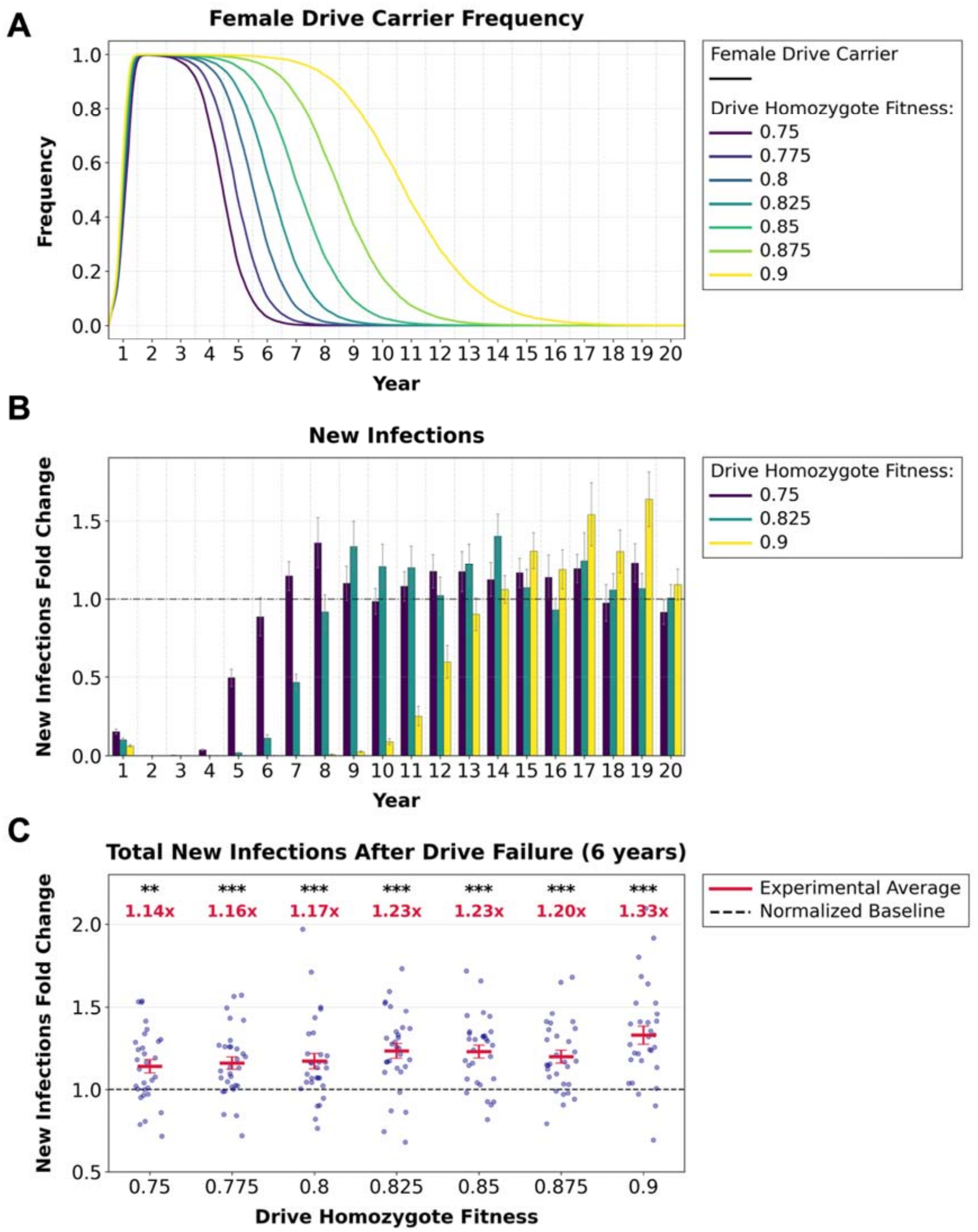
Rebound of dengue infections following modification drive failure. **(A)** Female drive carrier frequency under different drive homozygote fitness values. The functional resistance fraction was fixed at 0.005. Drive homozygote fitness was varied from 0.75 to 0.9. **(B)** Fold change in annual dengue infections relative to the baseline simulation for three representative drive homozygote fitness values. Bars show the mean across replicates, and error bars show standard error of the mean. **(C)** Fold change in total dengue infections during the 6-year period beginning in the first year when annual infections exceeded the baseline level. Each point represents one replicate. Red symbols indicate the mean and error bars show standard error of the mean. Each fitness value was simulated with 30 replicates. Imported dengue cases are excluded. Statistically significant differences compared to the no-drive control simulations were assessed using t-tests: ns, *p* ≥ 0.05; *, *p* < 0.05; **, *p* < 0.01; ***, *p* < 0.001.

The annual infection trajectories showed that higher drive homozygote fitness increased the period in which dengue infections were higher than baseline (Figure S8B). We compared the annual dengue infections in 3 representative groups with drive homozygote fitness of 0.75, 0.825, and 0.9, respectively (Figure 7B). At a fitness of 0.75, annual infections started to rebound in year 4, exceeded the baseline in year 7, and reached an early peak in year 8. At a fitness of 0.825, the most significant rebound was delayed to year 9. At a fitness of 0.9, infections remained below baseline for 6 years during the rebound process, but increased above baseline later and reached higher peak levels.

We then calculated total new infections during the six years beginning with the first year when average annual infections exceeded baseline (Figure 7C). Total infections exceeded the baseline under all fitness values, generally increasing with drive fitness and ranging from 1.14-fold to 1.33-fold of baseline. These results suggest that the slower and smoother loss of modification drive delays dengue rebound, but does not reduce the cumulative infection burden after rebound begins. However, in all simulations, total dengue cases were still substantially reduced by the gene drive compared to baseline.

## Discussion

Climate change and human activities are expanding the threat of dengue to wider geographic regions (Gibb et al. 2023; Childs et al. 2025). In the absence of specific treatments and with vaccine availability and efficiency still limited, using gene drives to control or modify mosquito populations could be a potential strategy for dengue control. Developing high-efficiency gene drive systems in *Aedes* mosquitoes has been challenging. Although efforts have been made to optimize drive conversion efficiency (Anderson et al. 2023), the choice of suitable promoters remains limited. Substantial fitness costs may also constrain drive performance (Li et al. 2020). It is therefore important to understand how gene drives perform in large populations and how effectively they can reduce dengue transmission, in order to assess how close newly constructed systems are to practical application and efficient dengue control. In this work, we built an *Aedes*-specific model incorporating human populations and dengue transmission, evaluating different homing gene drive systems. Our results suggest that even when a drive is not sufficiently powerful to eliminate the mosquito population, or eventually declines due to functional resistance emergence, it can still substantially reduce dengue infections and provide multi-year protection.

In our simulations, drive conversion rate and functional resistance occurrence rate were highly influential factors determining suppression drive performance. While a high drive conversion rate is critical for successful population elimination, the level currently achievable in *Aedes* mosquitoes may already be sufficient to suppress the population to a level that substantially reduces long-term dengue transmission. In contrast, functional resistance emergence can rapidly cause a suppression drive to fail, and these will have more time to form in a drive that lacks the ability to completely eliminate the population. Even when a drive has sufficient power to do this in simple models, spatial models can still prevent elimination due to the chasing effect (Champer et al. 2021; Zhang et al. 2024). Our results therefore suggest that minimizing the likelihood of functional resistance emergence should be a major focus for future drive design, which may require more extensive investigation of multiplexed gRNA target-site strategies (Yang et al. 2022; Champer et al. 2020) and conserved target sites (Kyrou et al. 2018). Other strategies such as “double-tap” could be considered if the range of functional alleles is limited (Bishop et al. 2022), but this may be hard to determine before releases into natural populations. This strategy would also require using additional gRNA promoters, which may be a limiting factor (using repeats of the same promoter leads to recombination and deletion (Green et al. 2023), while tRNA and ribozyme methods may substantially reduce expression efficiency (Yadav et al. 2026; Xu, Liu, et al. 2026). For any suppression drive to be successful in *Aedes*, it may also be necessary to minimize fitness costs due to somatic Cas9 expression

On the other hand, the performance of modification drives depended primarily on drive fitness to allow persistence in the face of small number of functional resistance alleles. The rescue element carried by the drive helps prevent the accumulation of nonfunctional resistance alleles, but the recoded copy may not completely complement the loss of target gene function, thereby imposing variable fitness costs on the drive (Hou et al. 2024; Metzloff et al. 2022; Xu, Liu, et al. 2026; Feng et al. 2026; Oberhofer, Ivy, and Hay 2021). Further optimization of the recoded gene sequence, including considerations of gene structure, may therefore be important for developing more effective rescue elements while minimizing fitness costs. Cargo genes can also increase fitness cost, requiring careful consideration of their selection and expression method. Also, while there may be cargos effective enough to address dengue transmission, it remains unclear if they would be effective across diverse *Aedes* and dengue genomes and what responses dengue might evolve.

Beyond the potential benefits of gene drives, the rebound of dengue infections following drive failure is noteworthy. Our results showed that both temporary suppression and modification drives were followed by rebounds in dengue transmission after drive failure, with both mean annual infections and peak infections across simulation replicates increasing above baseline levels for multiple years. This finding aligns with the resurgence of disease observed in many regions after withdrawal or weakening of vector control programs (Cohen et al. 2012; Raouf et al. 2017; Keita et al. 2023; Galick et al. 2026). Thus, although the overall effect of a drive may be beneficial in reducing dengue burden, elevated dengue peaks following drive failure could place additional pressure on healthcare systems, requiring careful analysis to ensure that the benefits of reduced total cases do not result in worse patient outcomes after drive failure due to overburdened healthcare systems.

Unlike most dengue models, our model focuses on simulating the effects of gene drives on dengue transmission rather than predicting dengue outbreaks themselves. We therefore simplified several factors involved in dengue transmission and primarily represented a setting with relatively stable dengue transmission over a 20-year period. This single setting is an important caveat to our conclusions. Nevertheless, the model includes sufficient flexibility to represent different epidemiological scenarios by adjusting mosquito carrying capacity, viral transmission rates, serotype frequencies and other parameters. The model could also be integrated with established dengue prediction frameworks incorporating geographic, climatic, and sociological data.

Another limitation of this work is the use of a panmictic population model. Spatial population structure may introduce additional dynamics, such as the chasing phenomenon (Champer et al. 2021; Liu, Teo, et al. 2023; Kläy et al. 2026), when wild-type individuals persist and escape from drive individuals, potentially altering dengue transmission. Interestingly, although spatial dynamics were not explicitly modelled in this study, a somewhat similar pattern may be echoed in the results of the sequential release of a second suppression drive targeting functional resistance alleles (Figure S4A-B), where wild-type individuals persist despite the release of the second drive and where the population size fluctuates cyclically. Incorporating spatial processes would increase computational demands, but emerging approaches such as machine-learning-assisted modeling may help reduce this burden and make more complex spatial simulations feasible (Allegretti, Sun, and Champer 2026).

Overall, our work provides a modeling framework for evaluating gene drive strategies for dengue control and identifies key factors that should be optimized for different types of gene drives. We also highlight the potential risks and consequences of drive failure, which should be carefully considered when evaluating gene drives for future field trials and applications. Future work could further investigate the role of spatial structure and develop region-specific models incorporating realistic geographic, climatic, and demographic data.

## Acknowledgements

We appreciate assistance from the High-Performance Computing Platform of the Center for Life Science at Peking University for cluster-based data collection. This study was supported with funding from the Center for Life Sciences, the National Natural Science Foundation of China (32270672, W2432018), the Li Ge Zhao Ning Life Science Research Fund, and the SLS-Qidong Innovation Fund.

## Supplemental Information

**Table S1.** Default parameters in this work.

| **Parameters** | **Default Value** |
|---|---|
| **Mosquito Ecology** |  |
| Off-season adult female population | 8,000 |
| Off-season adult population | 13,700 |
| Peak adult female population | 117,000 |
| Peak adult population | 66,000 |
| Average adult female lifespan (weeks) | 2.67 |
| Average adult male lifespan (weeks) | 1.42 |
| Gonotrophic cycle (weeks) | 1 |
| Average egg production per wild-type female per week | 30 |
| Weekly remating probability for females | 0.05 |
| Low-density growth rate | 6 |
| Favorable season duration (weeks) | 20 |
| Seasonal amplitude | 6.5 |
| **Human Dynamics** |  |
| Initial population | 10,000 |
| Weekly population inflow rate | 0.00085 |
| Weekly population outflow rate | 0.00075 |
| **Epidemiology Parameters** |  |
| Host-to-vector transmission rate | 0.4375 |
| Vector-to-host transmission rate | 0.6 |
| Proportion of historical previous infections | 0.8 |
| **Drive parameters** |  |
| Drive conversion rate | 0.8 |
| Late-germline cut rate | 0.5 |
| Embryo cut rate | 0.1 |
| Fitness of suppression drive female heterozygotes | 0.7 |
| Fitness of modification drive homozygotes | 0.9 |
| Fitness of modification drive heterozygotes | 0.95 (the square root of homozygote fitness) |
| Functional resistance fraction | 0 |

**Figure S1.**
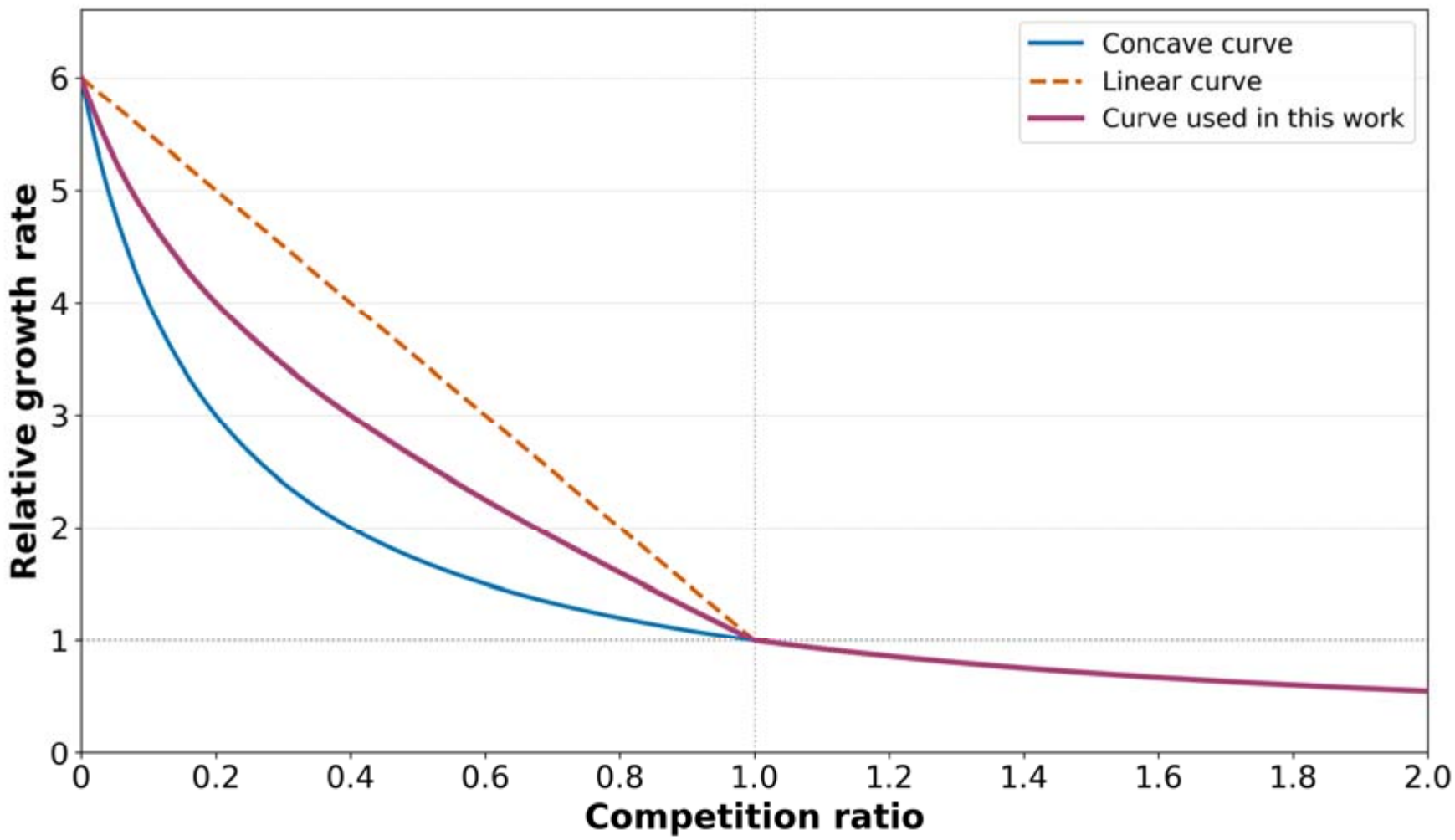
Shapes of density-dependent growth curves. The figure shows the shapes of the concave curve, linear curve, and curve used in this work. The figure was plotted with a default low-density growth rate of 6. See ‘*Aedes* population dynamics’ for details.

**Figure S2.**
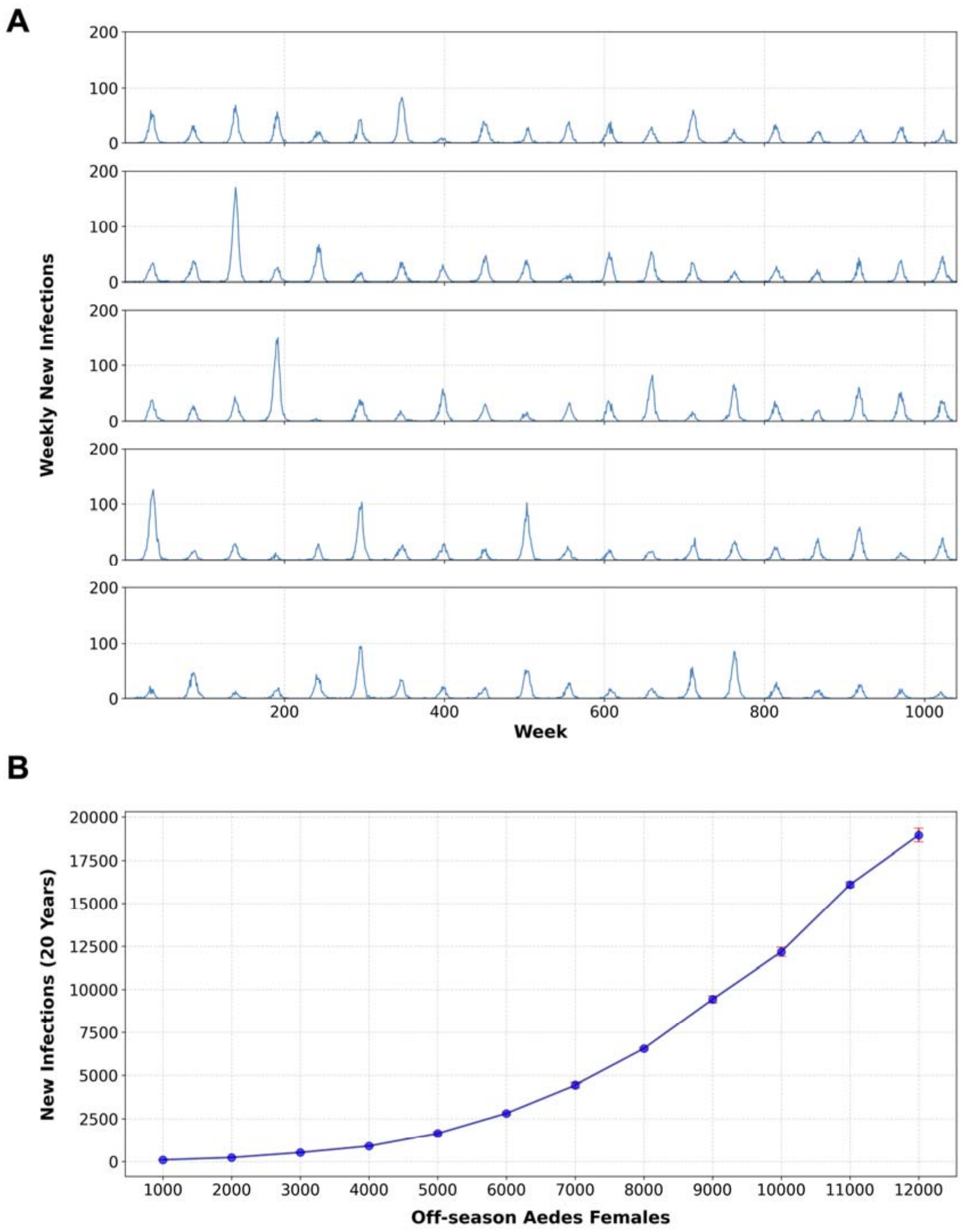
Variation in dengue transmission dynamics and the relationship between *Aedes* population size and dengue infections. **(A)** Weekly dengue infections over the 20-year simulation period in five independent baseline replicates without drive release. **(B)** Total dengue infections over the 20-year simulation period under different off-season *Aedes* female population levels (wet season levels are proportional to this value). Each point has 10 replicates, with error bars indicating the standard error of the mean. Imported dengue cases are excluded.

**Figure S3.**
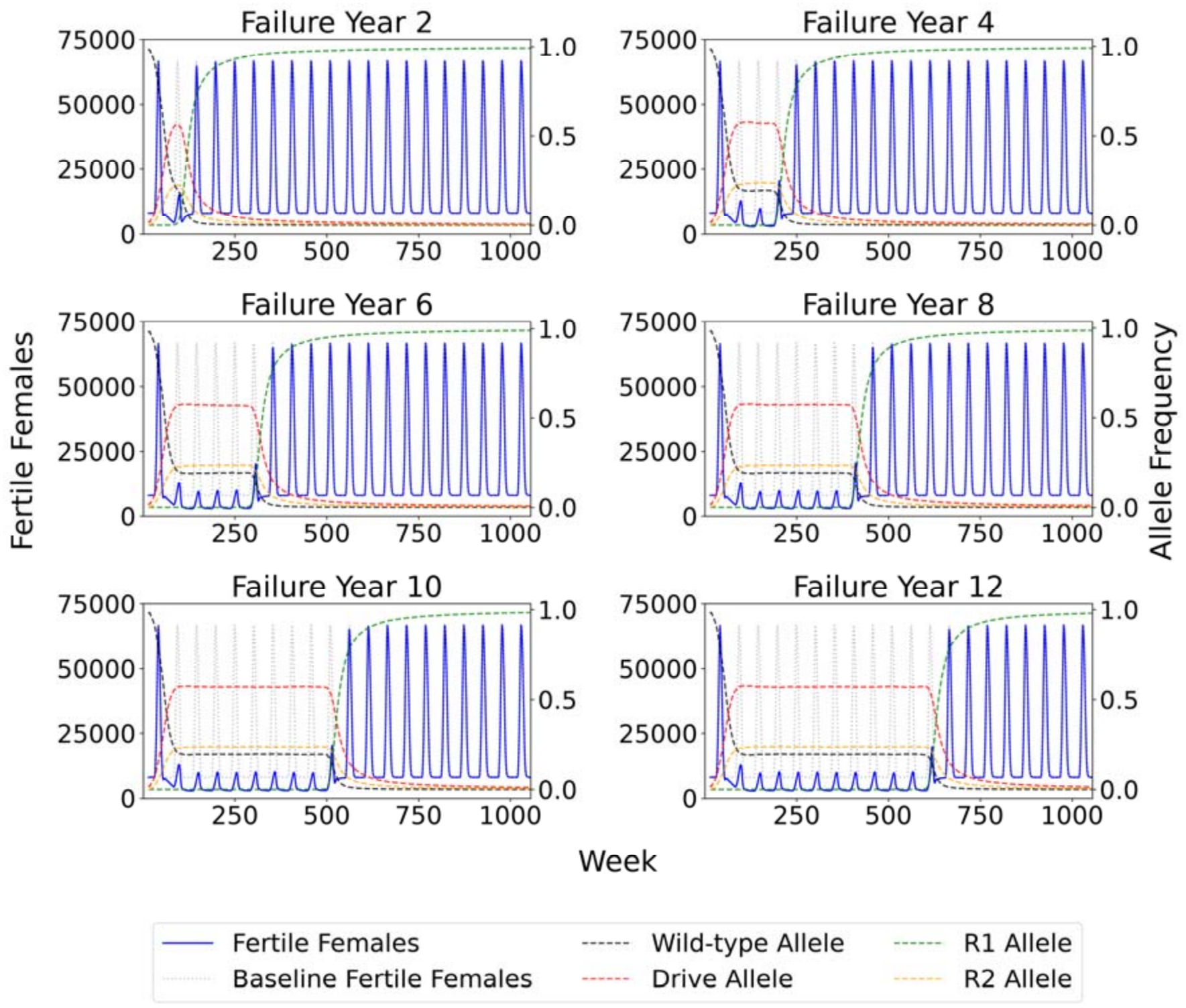
Fertile female population and allele frequencies following functional resistance allele introduction. The drive conversion rate and female heterozygote fitness were fixed at 0.7. The functional resistance rate of the drive was 0. Functional resistance alleles were introduced at the beginning of years 2, 4, 6, 8, 10, or 12 to induce drive failure. Each failure year had 100 replicates.

**Figure S4.**
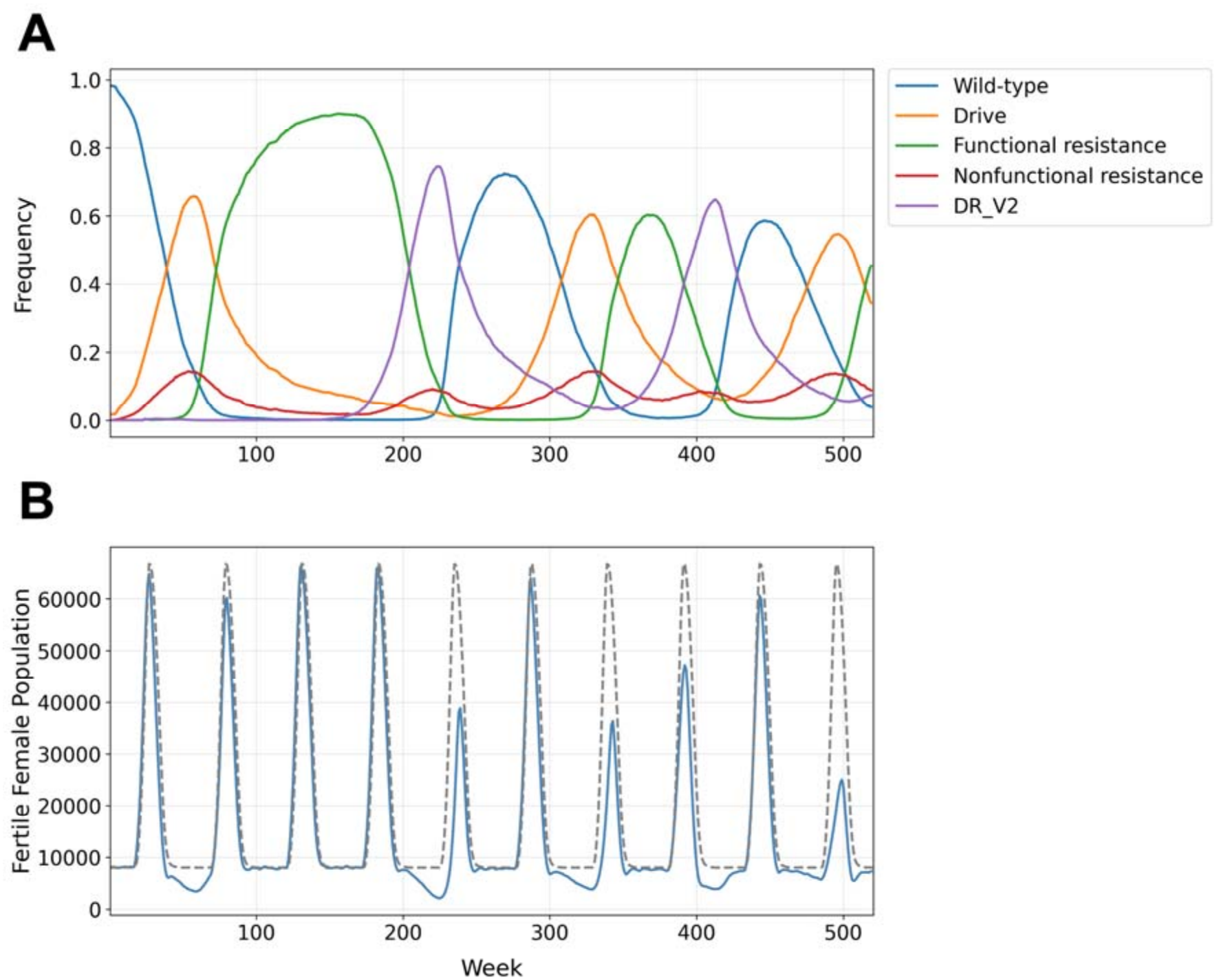
Population dynamics following sequential release of a second suppression drive targeting functional resistance alleles. **(A)** Frequencies of alleles over time. **(B)** Fertile female population over 10 years following release of the original suppression drive and subsequent release of DR_V2. The original drive was released at week 1, and DR_V2 targeting the functional resistance allele was released at week 40. The original drive used the default drive conversion rate and female fitness, whereas DR_V2 had a drive conversion rate of 0.9, a female heterozygote fitness of 0.7, and was assumed not to generate functional resistance alleles. Results are shown for a single replicate.

**Figure S5.**
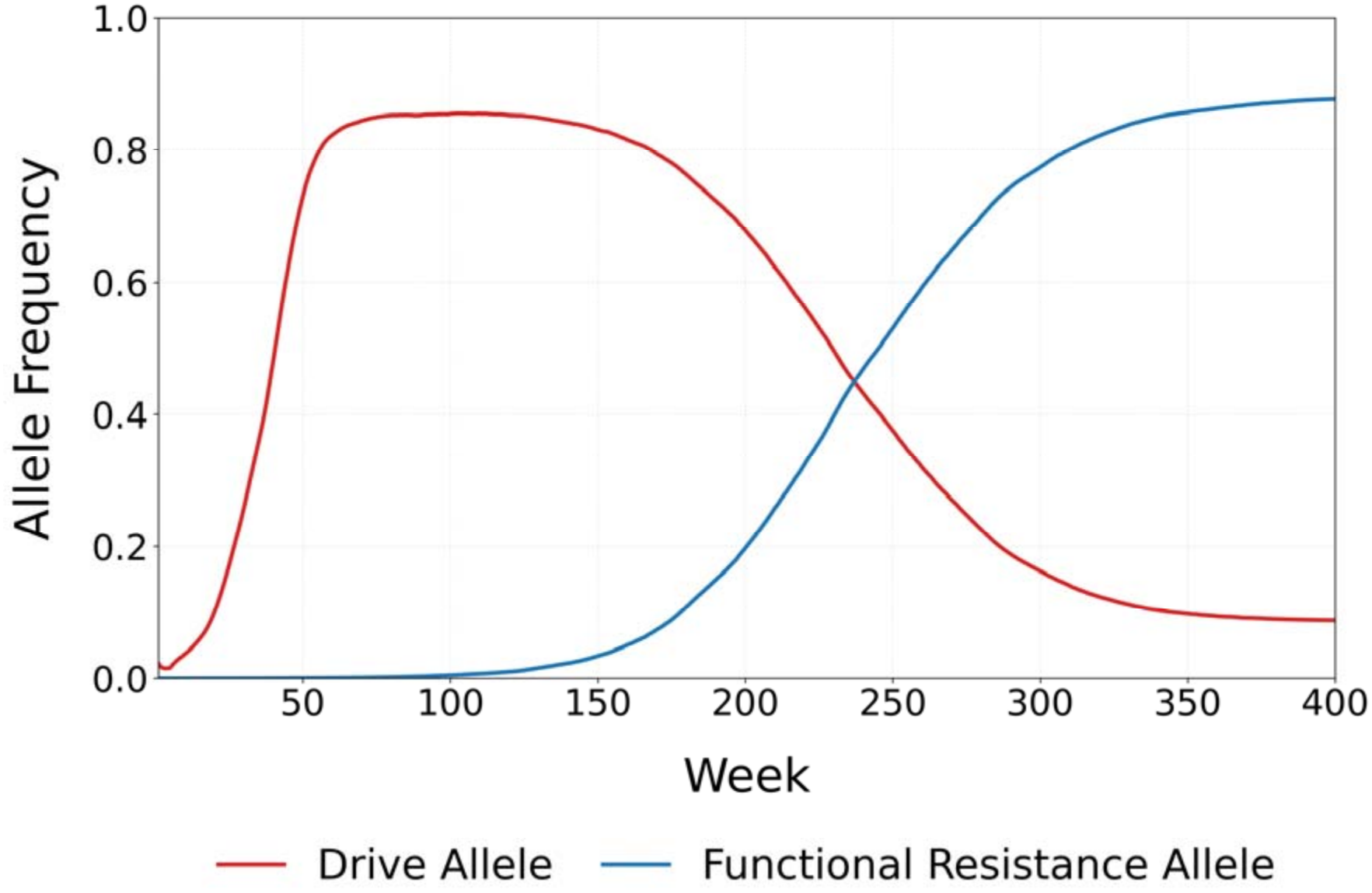
Drive and functional resistance allele frequency of a modification drive with a haplosufficient target. Drive homozygote fitness was fixed at 0.75, and functional resistance fraction was fixed at 0.001. Graphs show the average of 20 replicates.

**Figure S6.**
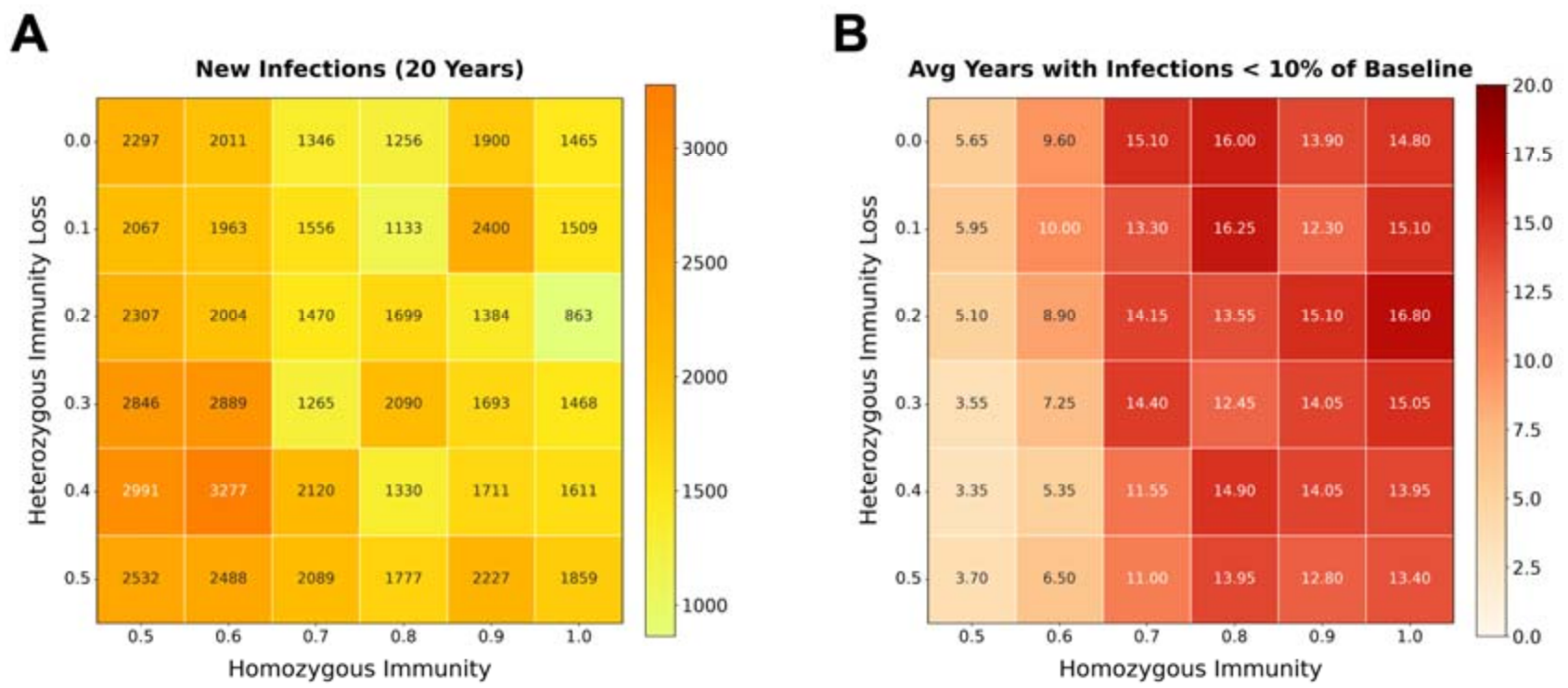
Influence of cargo efficacy on dengue control. **(A)** Total dengue infections over the 20-year simulation period under varying cargo efficacy (relative reduction in infection rate) in homozygous mosquitoes and relative loss (compared to homozygous) in heterozygous mosquitoes. **(B)** Average number of years during which annual dengue infections remained below 10% of the baseline level. Drive parameters were fixed at their default values, with a relative functional resistance allele rate of 10⁻³. Each spot had 20 replicates. Imported dengue cases are excluded.

**Figure S7.**
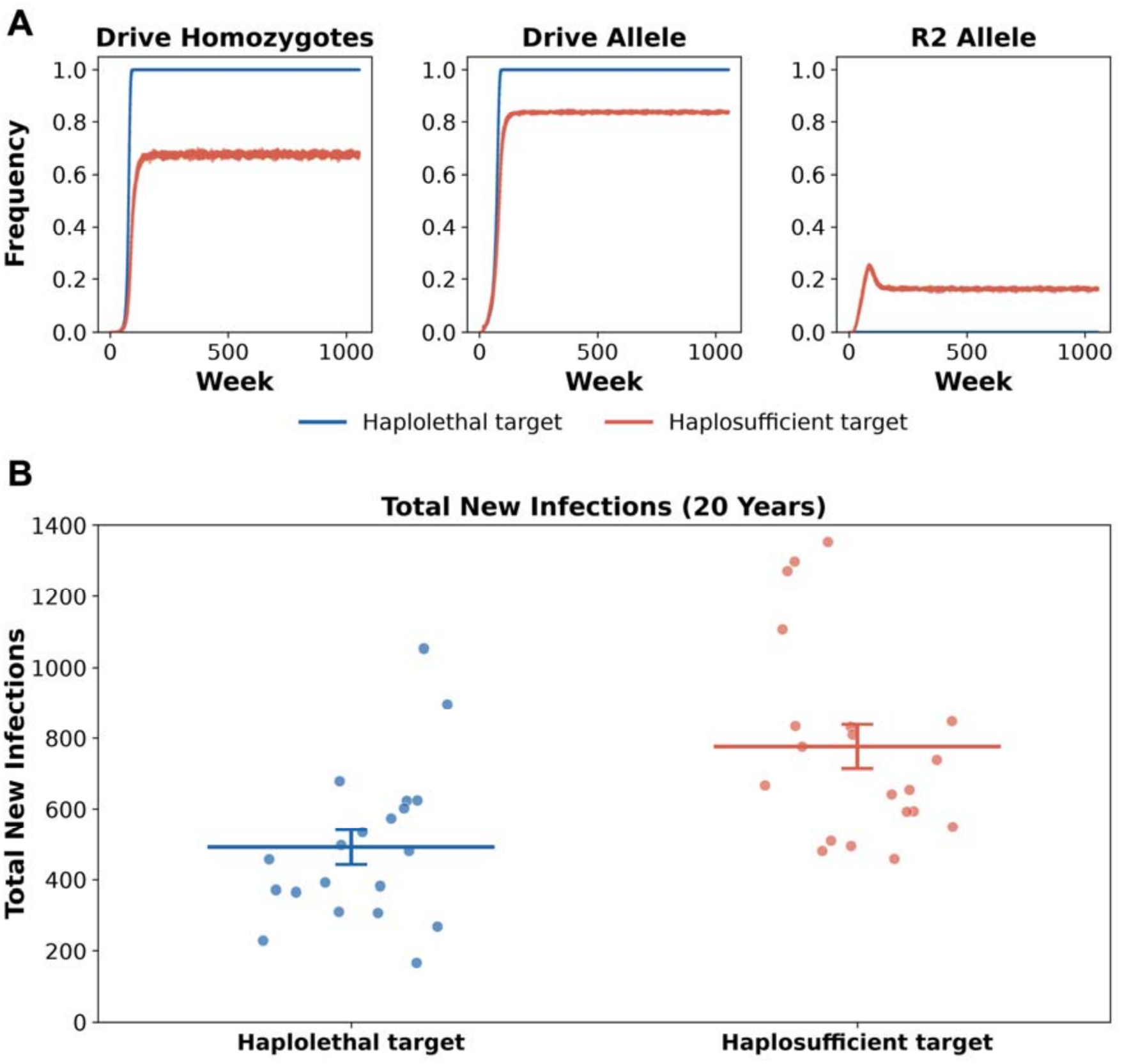
Comparison of modification drives targeting haplosufficient and haplolethal genes. **(A)** Frequencies of drive homozygotes, drive alleles, and nonfunctional resistance alleles following release of modification drives targeting a haplosufficient or haplolethal gene. **(B)** Total dengue infections over the 20-year simulation period for the two drives. Points represent individual replicates, horizontal lines indicate the mean, and error bars indicate the standard error of the mean. The drive conversion rate was fixed at 0.6, and all remaining wild-type alleles after cleavage were converted to nonfunctional resistance alleles in the germline. The drive homozygote fitness was set to 0.7, and no functional resistance alleles were formed. Homozygous and heterozygous cargo efficacy were set to 0.8 and 0.3, respectively. 20 replicates were simulated. Imported dengue cases are excluded.

**Figure S8.**
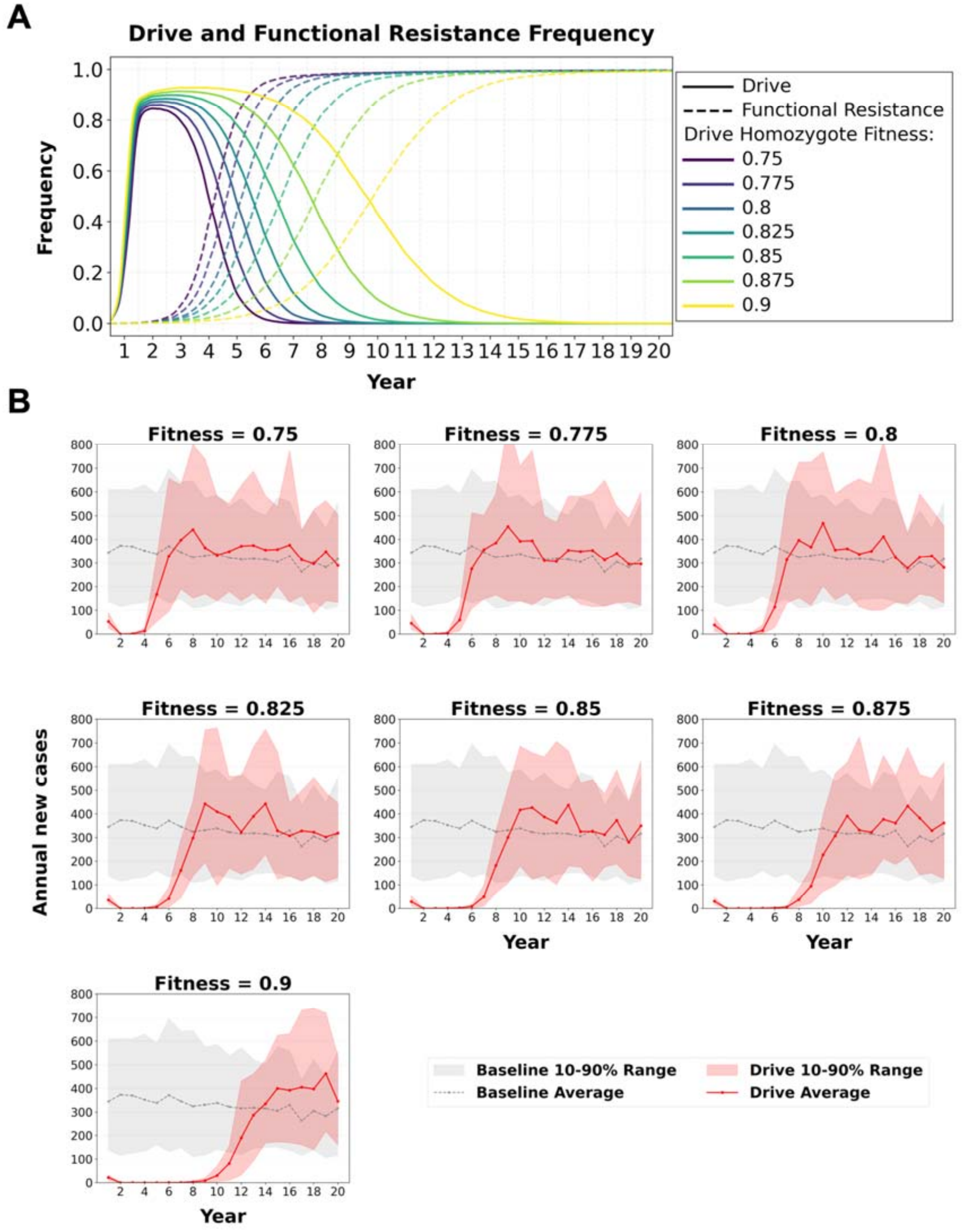
Rebound of dengue following modification drive failure at different drive homozygote fitness values. **(A)** Drive and functional resistance frequency under different drive homozygote fitness values. **(B)** Annual dengue infections following modification drive failure at different drive homozygote fitness values. The functional resistance fraction was fixed at 0.005. Drive homozygote fitness was varied from 0.75 to 0.9. Each fitness value had 30 replicates. Imported dengue cases are excluded.

